# Mechano-sensitized bispecific TCR targeting KRAS-G12D and G12C neoantigens elicits potent anti-tumor immunity

**DOI:** 10.64898/2026.12.06.771674

**Authors:** Junshuang Liu, Yan Zhou, Lan Li, Lijuan Chen, Mengke Pang, Mingyu Fan, Siqi Wu, Fei Shao, Bo Sun, Qi Li, Jian Chen, Xiang Zhao

## Abstract

Mutations in the KRAS gene are frequently observed in various cancers. Small-molecule drugs have been developed to specifically target KRAS point mutations at positions G12C, G12D, and G12V. Additionally, T cell receptor-engineered T cell (TCR-T) therapies have been designed to recognize neoantigens harboring these KRAS-G12C/D/V mutations; however, no TCR-T therapies targeting a broad spectrum of KRAS neoantigens have been reported to date. In this study, we present a bispecific TCR-T cell therapy capable of simultaneously targeting KRAS-G12D and KRAS-G12C neoantigens. Through histidine scanning, we achieved mechano-sensitization of the bispecific TCR, which significantly enhanced TCR signaling potency. The mechano-sensitized TCR-T cells demonstrated robust cytotoxicity against KRAS-G12D-positive colon cancer cells and KRAS-G12C-positive lung cancer cells in both in vitro and in vivo models, without eliciting off-target toxicity or alloreactivity. Mechanistic investigations revealed that mechano-sensitization augmented the formation of catch bonds between the bispecific TCR and KRAS-G12C/D neoantigens, thereby strengthening proximal TCR signaling. Structural analysis indicated that the bispecific TCR directly interacts with the cysteine and aspartate residues, providing a molecular basis for its dual specificity. This mechano-sensitized bispecific TCR-T cell therapy holds promise for expanding patient coverage and advancing TCR-T approaches into the realm of multi-specific targeting strategies.

## Introduction

Kirsten rat sarcoma viral oncogene homolog (KRAS), a member of the Ras superfamily, functions as a GTPase-bearing G protein. Mutations in KRAS are frequently observed across various malignancies, including colorectal carcinoma, pancreatic cancer, and lung cancer. The most common KRAS mutations comprise KRAS-G12D, KRAS-G12V, and KRAS-G12C^1–3^. These mutations represent compelling targets for therapeutic intervention. In recent years, significant advancements have been made in the development of small-molecule inhibitors targeting KRAS mutations. Notably, two KRAS-G12C inhibitors, AMG510 and MTRX849, have received FDA approval for the treatment of lung cancer. Nevertheless, the clinical efficacy of these small-molecule inhibitors remains limited, and resistance mechanisms may emerge^1,3^.

Mutated KRAS proteins can be processed into peptides harboring the KRAS-G12C/D/V mutations, which function as neoantigens presented by major histocompatibility complex (MHC) molecules. The resulting KRAS neoantigen-MHC complexes can be recognized by T cell receptors (TCRs), thereby eliciting anti-tumor T cell immune responses. TCRs specific to KRAS neoantigens can be transduced into patient-derived T cells to generate TCR-engineered T cells (TCR-T cells), which are subsequently adoptively transferred to patients as a form of immunotherapy^4,5^. The efficacy of TCR-T cell therapies can be further enhanced through TCR protein engineering or by overexpressing additional signaling molecules^4,6^. While affinity maturation of TCRs may increase the risk of off-target toxicity^7–9^, recent advances in mechano-sensitization engineering via histidine scanning have demonstrated the potential to augment tumor cell killing without inducing off-target effects^4,10–12^. Numerous TCR-T cell therapies targeting KRAS-G12D, KRAS-G12C, or KRAS-G12V neoantigens have been developed^13–32^, with several undergoing clinical evaluation^33–37^. However, to date, no multivalent TCRs capable of recognizing two or more KRAS neoantigens have been assessed in vivo. Furthermore, mechano-sensitization engineering by histidine scanning has not been previously applied to neoantigen-specific TCRs to evaluate whether this approach preserves high specificity without cross-reactivity toward wild-type antigens.

In this study, we report the development of a mechano-sensitized bispecific TCR-T cell therapy targeting both KRAS-G12D and KRAS-G12C neoantigens. We identified TCR4, derived from a healthy donor, which exhibits specificity for both KRAS-G12D and KRAS-G12C neoantigens. Through mechano-sensitization engineering employing histidine scanning, we generated TCR4 variants with enhanced TCR signaling strength and maintained specificity for both neoantigens. Importantly, neither TCR4 nor its engineered variants exhibited off-target toxicity or alloreactivity. T cells transduced with TCR4 or its variants effectively lysed KRAS-G12D- or KRAS-G12C-positive tumor cells in vitro and in vivo. Mechanistically, histidine scanning-based mechano-sensitization significantly prolonged the peak bond lifetime of TCR interactions with KRAS neoantigens under mechanical force. Additionally, membrane-proximal TCR signaling were enhanced by this engineering approach. TCR4 mediates recognition of both KRAS-G12D and KRAS-G12C neoantigens, while its variants further augment this dual specificity. Our findings provide proof-of-concept that a single TCR can target two predominant KRAS neoantigens and that mechano-sensitization engineering can potentiate TCR recognition of both. This strategy holds promise for the development of precise immunotherapies with broader patient applicability.

## Results

### Identification of KRAS Neoantigen-Specific T Cell Receptors

To identify T cell receptors (TCRs) with specificity for KRAS neoantigens, we developed a comprehensive screening approach that combines peptide-pulsed dendritic cell (DC) stimulation, peptide-major histocompatibility complex (pMHC) dextramer-based enrichment, single-cell RNA sequencing (scRNA-seq), and single-cell TCR sequencing (scTCR-seq) **(Figure 1A)**. Peripheral blood mononuclear cells (PBMCs) were collected from healthy donors homozygous for HLA-A*11:01, from which DCs were generated and CD8⁺ T cells were isolated. The DCs were loaded with a 10-mer KRAS-G12D mutant peptide restricted by HLA-A*11:01 and subsequently co-cultured with autologous CD8⁺ T cells to selectively expand antigen-reactive T cell populations. Post-stimulation, antigen-specific T cells were identified using HLA-A*11:01–KRAS-G12D pMHC dextramers. Flow cytometric analysis detected a minor subset of dextramer-positive T cells (approximately 0.021%), whereas no positive population was observed in the streptavidin control **(Figure 1B)**. The dextramer-positive T cells were then isolated via flow cytometric sorting and subjected to scRNA-seq and scTCR-seq to elucidate their transcriptional profiles and paired TCR sequences.

**Figure 1.**
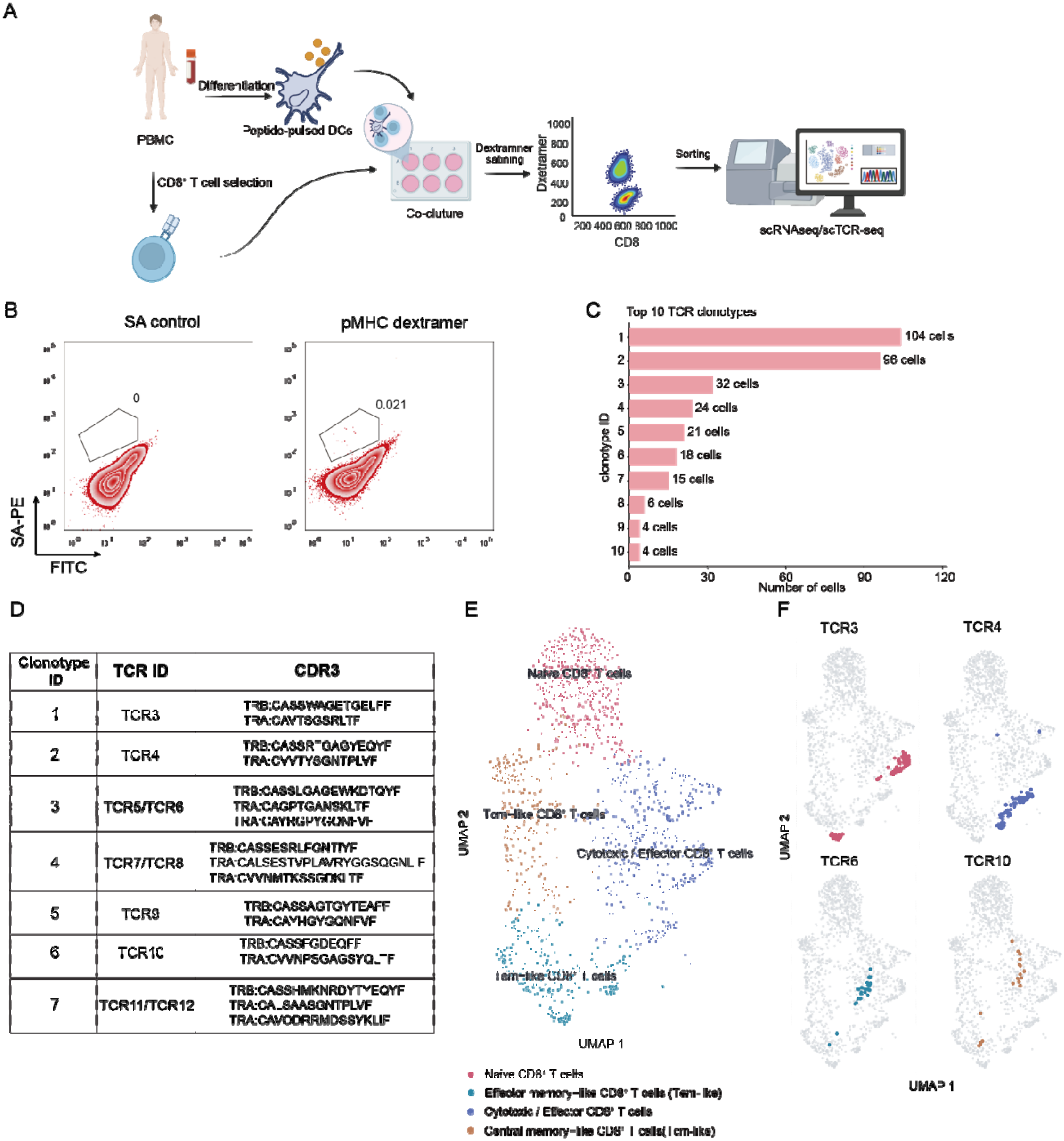
Identification and single-cell characterization of KRAS-G12D-reactive TCR clonotypes. (A) Schematic illustration of the experimental workflow for identifying KRAS-G12D neoantigen-specific TCRs. (B) Flow cytometry plots showing the identification of KRAS-G12D neoantigen-reactive CD8⁺ T cells using pMHC dextramer staining, with streptavidin (SA) staining as a negative control. (C) Distribution of the ten most abundant TCR clonotypes identified by scTCR-seq. Bars indicate the number of cells associated with each clonotype. (D) TCR clonotype identification and corresponding CDR3 amino acid sequences of the TCR α and β chains (TRA and TRB) for selected candidate TCRs. (E) UMAP visualization of scRNA-seq data showing four distinct CD8⁺ T cell subsets: naïve CD8⁺ T cells, effector memory-like CD8⁺ T cells (Tem-like), cytotoxic/effector CD8⁺ T cells, and central memory-like CD8⁺ T cells (Tcm-like). (F) UMAP visualization showing the distribution of four KRAS-G12D reactive TCR clonotypes (TCR3, TCR4, TCR6, and TCR10) across CD8⁺ T cell subsets.

Analysis of the scTCR-seq data revealed a heterogeneous TCR repertoire containing clonotypes with distinct abundances. Among the ten most abundant clonotypes, the two dominant clonotypes comprised 104 and 96 cells, respectively, whereas the remaining clonotypes were represented at lower frequencies **(Figure 1C)**. Analysis of paired TCRα and TCRβ sequences enabled the identification of candidate TCRs and their corresponding CDR3 amino acid sequences **(Figure 1D)**. These results provided a collection of TCR candidates for subsequent functional screening.

To further elucidate the transcriptional heterogeneity within the enriched T-cell population, we conducted unsupervised clustering analysis of the single-cell RNA sequencing (scRNA-seq) data. Uniform Manifold Approximation and Projection (UMAP) revealed four principal subsets of CD8⁺ T cells: naïve, central memory-like (Tcm-like), effector memory-like (Tem-like), and cytotoxic/effector CD8⁺ T cells **(Figure 1E)**. These subsets were characterized by distinct transcriptional profiles, including the expression of memory-associated genes such as TCF7, LEF1, and IL7R, alongside cytotoxic effector-related genes including GZMB, PRF1, GNLY, NKG7, and CCL5 **(Figure S1A)**. By integrating single-cell T-cell receptor sequencing (scTCR-seq) with scRNA-seq data, we were able to map individual TCR clonotypes onto the CD8⁺ T-cell transcriptional landscape. Importantly, four clonotypes—designated TCR3, TCR4, TCR6, and TCR10—that were subsequently confirmed to recognize the KRAS-G12D mutation, were predominantly localized within the cytotoxic/effector and Tem-like CD8⁺ T-cell subsets **(Figure 1F)**.

Subsequently, we examined whether cells harboring KRAS-G12D-reactive TCR clonotypes exhibited distinct functional transcriptional characteristics relative to other cells within the same subsets. Within the cytotoxic/effector CD8⁺ T-cell population, cells expressing these clonotypes demonstrated significantly increased expression of multiple genes linked to cytotoxicity, including GZMB, PRF1, GNLY, NKG7, GZMA, and CCL5 **(Figure S1B)**. A comparable transcriptional profile was observed in the Tem-like CD8⁺ T-cell subset, where clonotype-positive cells showed elevated expression of cytotoxic effector molecules and activation-related genes such as GZMB, PRF1, GNLY, NKG7, GZMA, GZMK, CCL5, and TNF **(Figure S1C)**. These results indicate that the KRAS-G12D-reactive clonotypes are associated with augmented cytotoxic and effector transcriptional programs.

### Identification of Wild-Type TCRs Specific for Multiple KRAS Neoantigens

To assess antigen recognition properties of candidate TCRs identified via single-cell sequencing, we cloned the ten most abundant clonotypes and evaluated their functional responses to KRAS-G12D peptide stimulation. Four TCRs (TCR3, TCR4, TCR6, and TCR10) demonstrated antigen-induced activation. Dose-dependent stimulation assays revealed increased expression of the early activation marker CD69 and elevated tumor necrosis factor (TNF) production across all four TCRs **(Figures 2A and 2B)**. Intracellular cytokine staining indicated marked CD8 co-receptor dependence, with robust TNF responses in CD8⁺ T cells and attenuated responses in CD4⁺ T cells **(Figure 2C)**. HLA-A*11:01–KRAS-G12D pMHC dextramer staining further confirmed recognition of the KRAS-G12D peptide–HLA-A*11:01 complex, with dextramer-positive populations ranging from approximately 6.14% to 9.17% in TCR-expressing cells, compared with 1.27% in PBMC controls **(Figure 2D)**.

**Figure 2.**
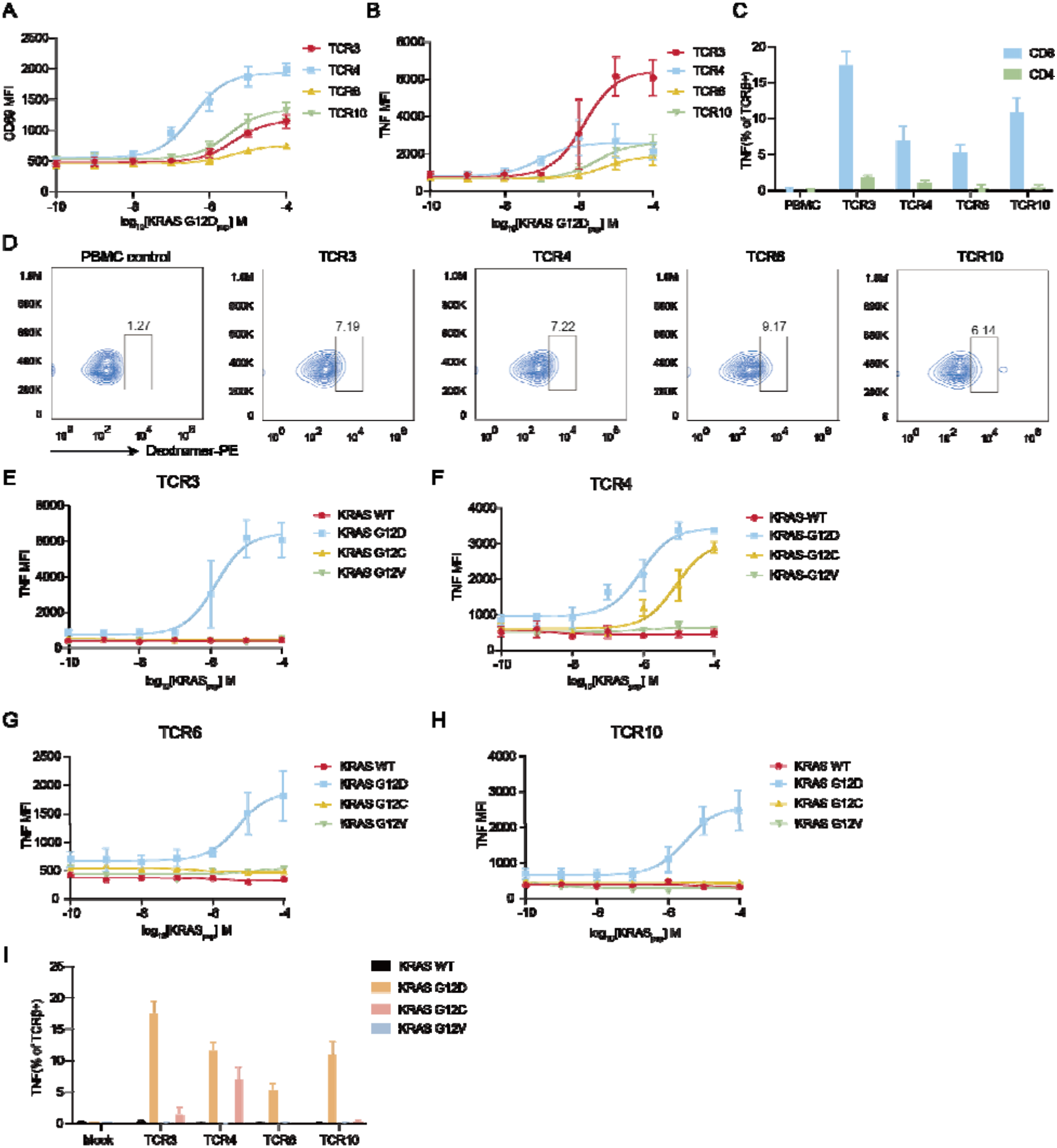
Identification of a bispecific TCR recognizing KRAS-G12D and KRAS-G12C neoantigens. (A) Dose-response curves of CD69 expression in SKW3 T cells expressing TCR3, TCR4, TCR6, or TCR10 following KRAS-G12D peptide stimulation. (B) Dose-response curves of TNF production in primary TCR-T cells following KRAS-G12D peptide stimulation. (C) Frequencies of TNF⁺ CD8⁺ and CD4⁺ T cells following KRAS-G12D peptide stimulation. (D) Representative flow cytometry plots showing KRAS-G12D pMHC dextramer staining of primary TCR-T cells. (E-H) Dose-response curves of TCR3 (E), TCR4 (F), TCR6 (G), and TCR10 (H) following stimulation with KRAS-WT, G12D, G12C, or G12V peptides. (I) Frequencies of TNF⁺ TCRβ⁺ cells following stimulation with different KRAS peptides. Data are presented as mean ± SD of technical triplicates and are representative of three independent experiments.

Subsequent analyses evaluated cross-reactivity to other prevalent KRAS mutations. TCR3, TCR6, and TCR10 preferentially recognized KRAS-G12D with minimal activation by KRAS-G12C, G12V, or wild-type peptides **(Figures 2E, 2G, and 2H)**. In contrast, TCR4 exhibited dual specificity, responding dose-dependently to both KRAS-G12D and KRAS-G12C, with greater sensitivity toward KRAS-G12D **(Figure 2F)**. Minimal responses to KRAS-G12V and wild-type peptides were observed. Intracellular cytokine assays corroborated TCR4’s dual recognition capacity **(Figure 2I)**.

We conducted an additional analysis to assess the impact of peptide length on antigen recognition by comparing 9-mer and 10-mer KRAS peptides. At a peptide concentration of 10⁻ M, all four T cell receptors (TCRs) exhibited robust responses to the 10-mer KRAS-G12D peptide, whereas the corresponding 9-mer peptide elicited minimal or no detectable tumor necrosis factor (TNF) response **(Figures S2A–S2D).** Importantly, TCR4 also demonstrated reactivity to the 10-mer KRAS-G12C peptide, further corroborating its capacity to recognize both mutant KRAS neoantigens **(Figure S2B)**. These results indicate that peptide length constitutes a critical factor influencing antigen recognition by the characterized TCRs under the experimental conditions employed.

To further elucidate the antigen recognition profile of TCR4, we conducted an expanded screening utilizing a panel of peptides featuring various amino acid substitutions at the KRAS residue G12. At a high peptide concentration (10⁻ M), the KRAS-G12D variant induced the most pronounced CD69 and TNF responses, followed by KRAS-G12M and several other substitutions, including G12F and G12C **(Figures S2E and S2F)**. Although responses to additional G12 mutant peptides were detected, their activation levels were generally lower compared to those elicited by KRAS-G12D. These findings suggest that TCR4 exhibits a broader peptide recognition capacity under conditions of high peptide concentration, while demonstrating particularly strong dose-dependent recognition of KRAS-G12D and KRAS-G12C variants.

Taken together, these findings designate TCR4 as a promising T-cell receptor candidate with the ability to recognize both KRAS-G12D and KRAS-G12C neoantigens. Its dual specificity, coupled with its advantageous antigen sensitivity and minimal reactivity toward KRAS-WT peptides, led to the selection of TCR4 for subsequent mechano-sensitization engineering aimed at augmenting its antigen recognition capabilities and T-cell effector functions.

### Mechano-Sensitization Engineering of TCR

After identifying TCR4 as a T-cell receptor capable of recognizing both KRAS-G12D and KRAS-G12C neoantigens, we aimed to improve its antigen recognition sensitivity through mechano-sensitization engineering. To achieve this, we conducted histidine scanning mutagenesis across the complementarity-determining regions (CDRs) of TCR4 **(Figure 3A)** to pinpoint critical hotspot residues where histidine substitution might augment T-cell activation. Upon stimulation with the KRAS-G12D peptide, several histidine-substituted TCR4 variants demonstrated enhanced activation relative to the wild-type TCR4 (TCR4 WT).

**Figure 3.**
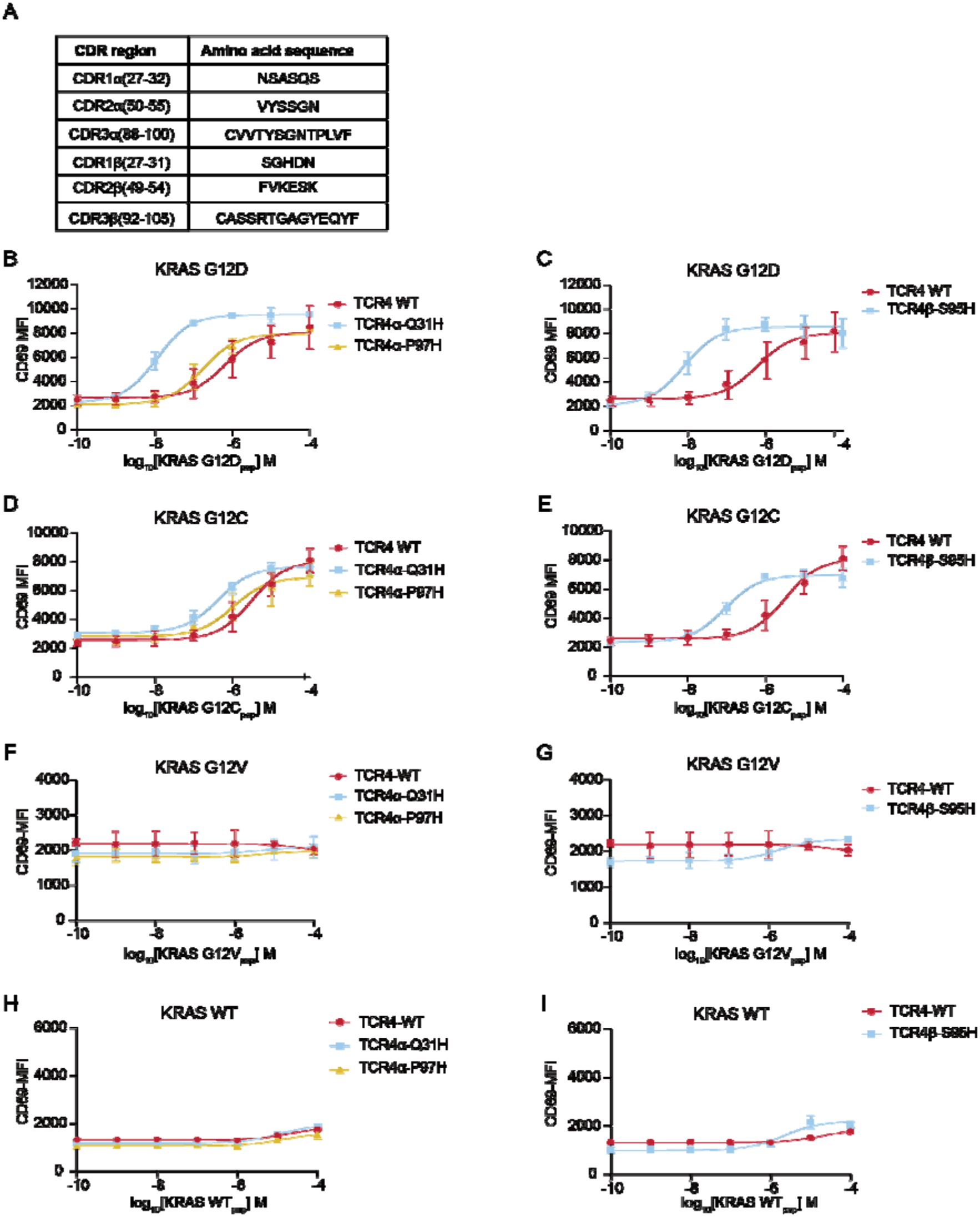
Histidine scanning enhances TCR4 recognition of KRAS-G12D and KRAS-G12C neoantigens. (A) Sequence of TCR4 CDRs predicted by IMGT. (B, C) CD69 dose-response curves of TCR4 WT and histidine-scanning variants in the TCR α-chain (B) or β-chain (C) following KRAS-G12D peptide stimulation. (D, E) CD69 dose-response curves of TCR4 WT and histidine-scanning variants in the TCR α-chain (D) or β-chain (E) following KRAS-G12C peptide stimulation. (F, G) CD69 dose-response curves of TCR4 WT and histidine-scanning variants in the TCR α-chain (F) or β-chain (G) following KRAS-G12V peptide stimulation. (H, I) CD69 dose-response curves of TCR4 WT and histidine-scanning variants in the TCR α-chain (H) or β-chain (I) following KRAS-WT peptide stimulation. Data are presented as mean ± SD of technical triplicates and are representative of three independent experiments.

Notably, the TCR4α-Q31H variant exhibited the most significant increase in activation **(Figure 3B)**. Additionally, the TCR4α-P97H substitution also resulted in elevated activation levels **(Figure 3B)**, and a corresponding substitution at position S95H in the β-chain similarly enhanced TCR4 responsiveness to KRAS-G12D stimulation **(Figure 3C)**.

Subsequently, we examined whether the introduced histidine substitutions could also enhance the recognition of KRAS-G12C. Notably, the TCR4α-Q31H variant demonstrated increased antigen sensitivity toward KRAS-G12C, eliciting a more pronounced CD69 expression compared to the wild-type TCR4 at relatively low peptide concentrations **(Figure 3D).** Additionally, both the TCR4α-P97H and the TCR4β-S95H histidine variants exhibited augmented responses to KRAS-G12C to varying extents **(Figures 3D and 3E)**. To assess whether these modifications affected antigen recognition specificity, we further evaluated the responses of the engineered variants to KRAS-G12V and KRAS wild-type peptides. None of the histidine-substituted variants showed significant dose-dependent activation upon KRAS-G12V stimulation, and only minimal responses were detected with KRAS wild-type peptides at the highest concentrations tested **(Figures 3F–3I)**. Collectively, these results indicate that histidine scanning can enhance TCR4-mediated recognition of KRAS-G12D and KRAS-G12C neoantigens while largely maintaining the receptor’s preferential specificity for these mutant epitopes.

To further refine the functional hotspots identified through histidine scanning, we conducted systematic amino acid saturation mutagenesis at three selected residues: TCRα31, TCRα97, and TCRβ95. Substitutions encompassing all 20 canonical amino acids were introduced at these positions. The resulting TCR variants were assessed for their activation responses upon stimulation with KRAS-G12D, G12C, G12V, and wild-type peptides **(Figure S3)**. Several substitutions at each site demonstrated enhanced T-cell activation relative to the wild-type TCR4. Notably, specific substitutions at TCRα31 significantly increased sensitivity to KRAS-G12D, while modifications at TCRα97 and TCRβ95 also yielded improvements in T-cell activation, albeit to varying extents **(Figures S3A–S3C)**. Similarly, multiple variants exhibiting augmented activation were identified following stimulation with KRAS-G12C, with the degree of enhancement dependent on both the substituted residue and the identity of the amino acid introduced **(Figures S3D–S3F)**.

Subsequently, we investigated whether the augmented antigen responsiveness observed in these saturation-mutagenesis variants was associated with alterations in recognition specificity. The majority of variants demonstrating enhanced responses to KRAS-G12D and KRAS-G12C retained minimal activation levels upon stimulation with KRAS-G12V or KRAS-WT **(Figures S3G–S3L)**. However, notably, two substitutions at position TCRα97, namely P97E and P97Q, elicited dose-dependent responsiveness to KRAS-G12V, indicating that targeted modifications at this residue may expand the antigen recognition repertoire of TCR4 **(Figure S3H)**. Crucially, both variants also showed increased cross-reactivity toward KRAS-WT peptides **(Figure S3K)**, reflecting diminished discrimination between mutant and wild-type KRAS. Due to the potential risk associated with off-target recognition, P97E and P97Q variants were consequently excluded from further analyses.

Collectively, these findings demonstrate that the integration of histidine scanning with amino acid saturation mutagenesis facilitates the identification of critical residues and functional variants that improve TCR4-mediated antigen recognition. Notably, the results underscore the importance of balancing heightened antigen sensitivity with the maintenance of mutant-selective recognition. Among the engineered variants, TCR4α-Q31H displayed a favorable functional profile, exhibiting enhanced responsiveness to both KRAS-G12D and KRAS-G12C while showing limited reactivity toward KRAS-G12V and KRAS-WT. Consequently, TCR4α-Q31H was selected for further investigation into its T-cell effector functions and the mechanistic basis of its increased antigen sensitivity.

### *In Vitro* Effector Functions of KRAS Neoantigen-Specific TCRs

Subsequently, we evaluated the in vitro antitumor activity of TCR4 and its mechano-sensitized variants. The wild-type TCR4 (TCR4 WT) and three single-point mutant variants (TCR4α-Q31H, TCR4α-P97H, and TCR4β-S95H) were expressed in primary T cells, which were then stimulated with graded concentrations of KRAS-G12D or KRAS-G12C peptides. Consistent with previous observations, the TCR4α-Q31H variant demonstrated the most significant increase in TNF expression following KRAS-G12D stimulation and exhibited substantially enhanced responses to KRAS-G12C, whereas the other variants showed only modest improvements **(Figures 4A and 4B)**.

**Figure 4.**
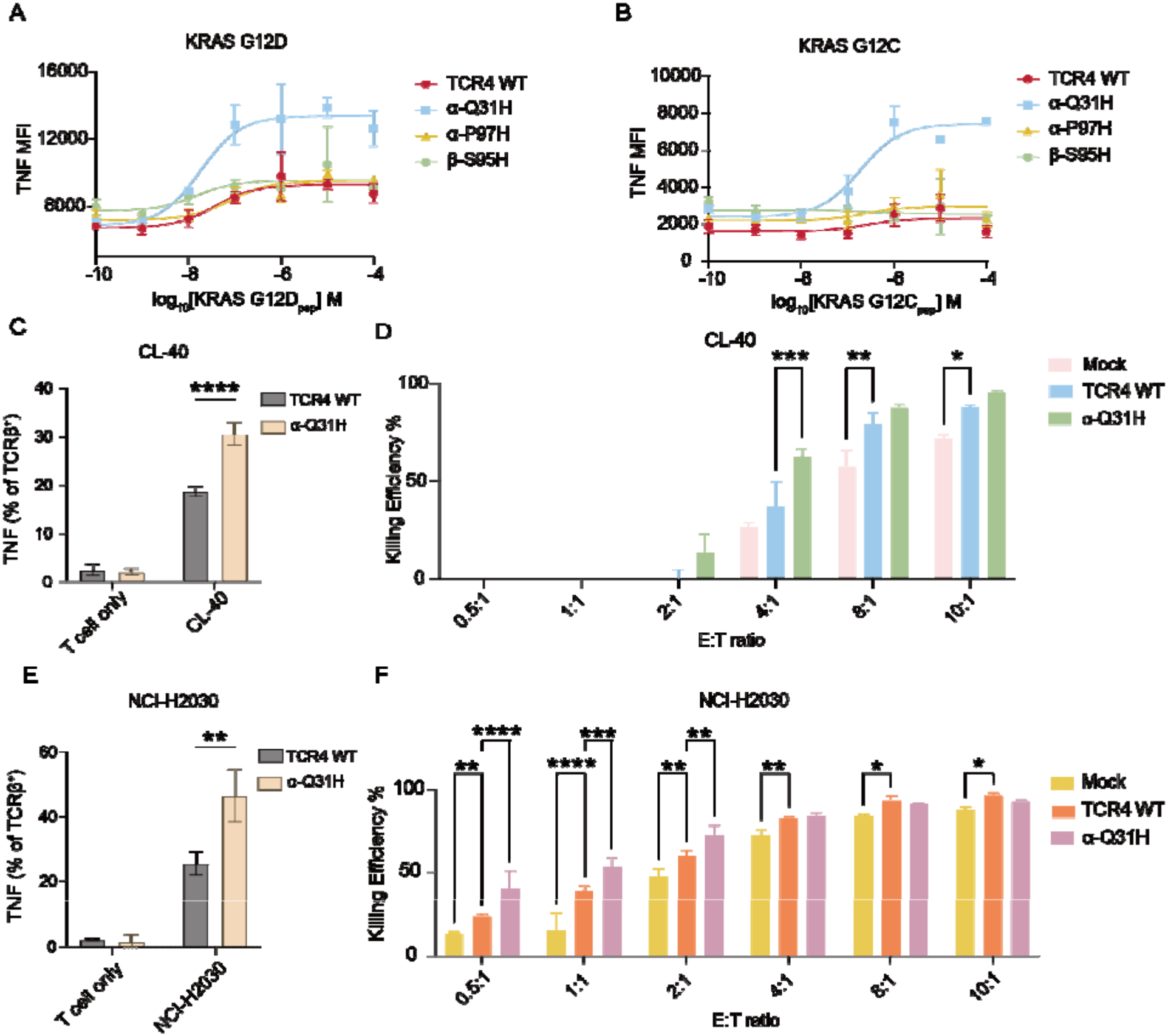
Mechano-sensitized TCR4 enhances T-cell activation and anti-tumor effector functions in vitro. (A, B) TNF dose-response curves of primary T cells expressing TCR4 WT or the indicated TCR4 variants following KRAS-G12D (A) or KRAS-G12C (B) peptide stimulation. (C) TNF responses of TCR4 WT and TCR4α-Q31H engineered T cells following co-culture with CL-40 tumor cells, measured by flow cytometry. (D) Killing efficiency of TCR4 WT and TCR4α-Q31H engineered T cells against CL-40 tumor cells at different E:T ratios. (E) TNF responses of TCR4 WT and TCR4α-Q31H engineered T cells following co-culture with NCI-H2030 tumor cells, measured by flow cytometry. (F) Killing efficiency of TCR4 WT and TCR4α-Q31H engineered T cells against NCI-H2030 tumor cells at different E:T ratios. Data are presented as mean ± SD of technical triplicates and are representative of three independent experiments. Statistical significance was determined by one-way ANOVA (C, E) or two-way ANOVA (D, F). n.s., not significant; \**P* < 0.05; \*\**P* < 0.01; \*\*\**P* < 0.001; \*\*\*\**P* < 0.0001.

To assess the antitumor efficacy of TCR-engineered T cells, we conducted co-culture experiments using KRAS-mutant tumor cell lines. Initially, CL-40 cells, which endogenously express HLA-A*11:01 and carry the KRAS-G12D mutation, served as target cells. T cells engineered with the TCR4α-Q31H variant demonstrated significantly elevated TNF production relative to both TCR4 wild-type and mock-transduced controls **(Figure 4C)**. Cytotoxicity assays indicated tumor cell lysis that was dependent on the effector-to-target (E:T) ratio, with TCR4α-Q31H T cells exhibiting superior killing efficiency, particularly at lower and intermediate E:T ratios **(Figure 4D)**.

In a parallel set of experiments, we examined TCR-T cell responses against NCI-H2030 cells, which naturally express HLA-A*11:01 and possess the KRAS-G12C mutation. Co-culture with NCI-H2030 cells elicited enhanced TNF secretion and cytotoxic activity in TCR4α-Q31H-engineered T cells compared to TCR4 wild-type and mock controls. Notably, the differences in tumor cell killing were most pronounced at lower effector-to-target ratios **(Figures 4E and 4F)**.

Building upon the functional enhancements achieved through single-point mutations, we subsequently investigated whether the combination of advantageous substitutions at key residues identified during TCR4 engineering could further augment antigen responsiveness. To this end, we constructed a series of combinatorial TCR4 variants incorporating mutations at TCRα positions 31 and 97, as well as TCRβ position 95, and evaluated their responses to KRAS-G12D and KRAS-G12C peptides. Dose-response analyses demonstrated that several combinatorial variants either maintained or improved antigen-induced TNF expression relative to the wild-type TCR4, with the double mutant TCR4α-Q31H+P97H exhibiting the most pronounced antigen responsiveness among the tested variants **(Figures S4A and S4B)**. Nonetheless, the degree of enhancement varied across different combinations, indicating that the effects of individual substitutions were not strictly additive.

We selected the TCR4α-Q31H+P97H variant for further functional characterization in primary T cells. Upon co-culture with CL-40 cells, T cells expressing TCR4α-Q31H+P97H demonstrated elevated TNF production compared to those expressing wild-type TCR4 **(Figure S4C)**. Moreover, TCR4α-Q31H+P97H-engineered T cells exhibited significant tumor cell cytotoxicity across various effector-to-target (E:T) ratios, showing improved killing at certain ratios and comparable efficacy at higher ratios relative to wild-type TCR4 **(Figure S4D)**. Similarly, co-culture with NCI-H2030 cells elicited greater TNF responses in TCR4α-Q31H+P97H-expressing T cells than in their wild-type counterparts **(Figure S4E)**. However, despite retaining substantial antitumor activity, TCR4α-Q31H+P97H did not consistently surpass wild-type TCR4 in cytotoxic performance across all E:T ratios tested **(Figure S4F)**. These findings suggest that enhancements in antigen-induced cytokine secretion do not necessarily correspond to proportional increases in tumor cell killing efficacy.

Collectively, these results indicate that both single-point and combinatorial modifications of TCR4 can augment antigen recognition and antitumor effector functions in primary T cells. Specifically, the TCR4α-Q31H variant demonstrated significant and consistent functional enhancements against tumor cells expressing KRAS-G12D and KRAS-G12C. In contrast, the double-mutant TCR4α-Q31H+P97H exhibited increased antigen-induced cytokine production but did not consistently improve cytotoxic activity. These findings justify the prioritization of TCR4α-Q31H for further mechanistic investigations and evaluation of its antitumor efficacy in vivo.

### Assessment of Off-Target Toxicity and Alloreactivity

Although the TCR4α-Q31H variant demonstrated enhanced antigen recognition and augmented anti-tumor effector functions, the increased sensitivity of this T-cell receptor (TCR) may also predispose it to unintended cross-reactivity with structurally analogous peptides or unrelated peptide–HLA complexes. To address this concern, we conducted a comprehensive evaluation of the antigen recognition specificity and potential off-target reactivity of both the wild-type TCR4 (TCR4 WT) and the engineered TCR4α-Q31H. This assessment employed alanine/glycine (A/G) scanning mutagenesis, sequence-based off-target peptide screening, and cell line-based alloreactivity assays.

Initially, A/G scanning was performed on KRAS-G12D and KRAS-G12C peptides to delineate amino acid residues critical for recognition by TCR4 WT and TCR4α-Q31H. Each residue within the peptides was systematically substituted with alanine or glycine, followed by evaluation of T-cell activation via CD69 expression. Activation levels were normalized relative to a DMSO control (0%) and the corresponding unmodified KRAS mutant peptide (100%). For KRAS-G12D recognition, both TCR4 WT and TCR4α-Q31H exhibited distinct positional dependencies, with substitutions at several residues significantly diminishing T-cell activation **(Figures 5A and 5B)**. Based on the tolerance to substitutions observed, recognition motifs were defined as x-x-x-G-A-D-x-V-G-K for TCR4 WT and x-x-x-G-A-D-x-V-G-x for TCR4α-Q31H, where “x” denotes amino acid positions permissive to variation within the derived sequence pattern.

**Figure 5.**
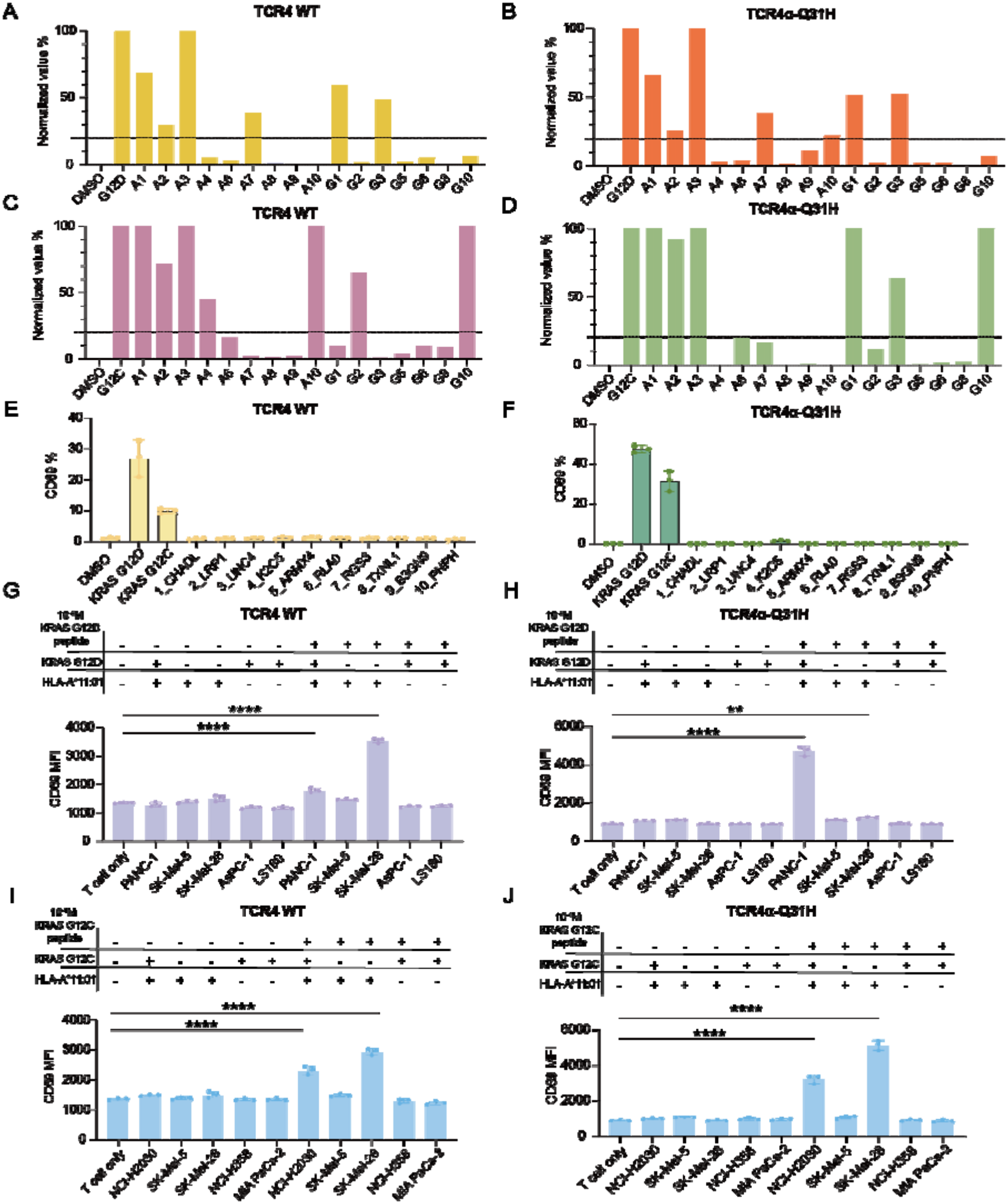
Specificity and alloreactivity assessment of TCR4 and its mechano-sensitized variant. (A, B) Alanine/glycine (A/G) scanning of KRAS-G12D peptide recognition by TCR4 WT (A) and TCR4α-Q31H (B) at a peptide concentration of 10⁻▯ M. (C, D) A/G scanning of KRAS-G12C peptide recognition by TCR4 WT (C) and TCR4α-Q31H (D) at a peptide concentration of 10⁻▯ M. (E, F) Identification of potential off-target peptides using the ScanProsite tool based on peptide recognition motifs derived from A/G scanning. (G, H) Flow cytometric analysis of CD69 expression in T cells expressing TCR4 WT (G) or TCR4α-Q31H (H) following stimulation with ScanProsite-identified potential off-target peptides at 10⁻ M. (I, J) Alloreactivity screening of TCR4 WT (I) and TCR4α-Q31H (J) against a panel of KRAS-G12D-expressing cell lines, assessed by CD69 expression. (K, L) Alloreactivity screening of TCR4 WT (K) and TCR4α-Q31H (L) against a panel of KRAS-G12C-expressing cell lines, assessed by CD69 expression. For A/G scanning (A–D), T-cell activation was normalized by setting the DMSO control to 0% and the corresponding unmodified KRAS-G12D or KRAS-G12C peptide response to 100%. Data are presented as mean ± SD of technical triplicates and are representative of three independent experiments. Statistical significance was determined by two-way ANOVA. n.s., not significant; \**P* < 0.05; \*\**P* < 0.01; \*\*\**P* < 0.001; \*\*\*\**P* < 0.0001.

Similarly, A/G scanning of KRAS-G12C revealed a recognition pattern distinct from that of KRAS-G12D **(Figures 5C and 5D)**. The corresponding motifs were characterized as x-x-x-x-A-C-G-V-G-x for TCR4 WT and x-x-x-G-A-C-G-V-G-x for TCR4α-Q31H. Notably, these motifs differed between the wild-type receptor and the engineered variant, indicating that the Q31H substitution modulated the sequence constraints governing peptide recognition. Collectively, these results demonstrate that TCR4 recognition of KRAS-G12D and KRAS-G12C peptides is contingent upon specific peptide sequence features, and that the engineered Q31H substitution alters the recognition pattern without abrogating responsiveness to either neoantigen.

To assess whether these recognition motifs might facilitate unintended responses to alternative peptides, we employed the ScanProsite tool to identify potential off-target sequences corresponding to the four A/G scanning-derived motifs. The selected candidate peptides were synthesized and subsequently tested for their capacity to activate T cells expressing either the wild-type TCR4 or the TCR4α-Q31H variant. At a peptide concentration of 10⁻ M, both TCR variants responded to their respective cognate KRAS-G12D and KRAS-G12C peptides, with TCR4α-Q31H demonstrating a more pronounced CD69 activation compared to TCR4 wild-type **(Figures 5E and 5F)**. Conversely, the remaining candidate peptides elicited minimal or no detectable T-cell activation. These findings indicate that the increased antigen sensitivity observed in TCR4α-Q31H does not correspond with a broadly elevated cross-reactivity toward the candidate peptides identified by ScanProsite under the experimental conditions employed.

We conducted a further evaluation of potential alloreactivity by analyzing the responses of T cells expressing either wild-type TCR4 (TCR4 WT) or the TCR4α-Q31H variant to a diverse array of cell lines characterized by distinct HLA backgrounds, including those associated with KRAS-G12D and KRAS-G12C mutations. Both TCR variants demonstrated selective activation in response to tumor cell lines known to be responsive, while the majority of other tested cell lines elicited comparatively low levels of CD69 expression **(Figures 5G–5J)**. Although TCR4α-Q31H generally exhibited heightened activation within responsive cellular contexts, this increased responsiveness did not translate into broad activation across the entire panel of cell lines.

Taken together, these results offer an initial delineation of the antigen recognition profiles and potential safety considerations for TCR4 WT and TCR4α-Q31H. Notably, despite its augmented recognition of KRAS-G12D and KRAS-G12C epitopes, TCR4α-Q31H preserved a favorable degree of antigen recognition specificity across the evaluated peptide and cell line panels.

### Mechanism of KRAS neoantigen recognition by mechano-sensitized TCRs

To investigate the mechanistic basis underlying the enhanced antigen responsiveness of TCR4α-Q31H, we examined the force-dependent binding kinetics of TCR4 WT and TCR4α-Q31H with HLA-A11:01–KRAS-G12D and HLA-A11:01–KRAS-G12C complexes using single-molecule optical tweezers. Both TCRs exhibited force-dependent changes in bond lifetime, with an initial increase followed by a decrease as the applied force increased, consistent with catch-bond behavior **(Figures 6A and 6B)**. Notably, TCR4α-Q31H displayed prolonged TCR–pMHC bond lifetimes compared with TCR4 WT, particularly at intermediate forces, with both interactions reaching their maximum mean lifetimes at approximately 10 pN. This enhancement was observed for both KRAS-G12D and KRAS-G12C, with a particularly pronounced increase in bond lifetime for the KRAS-G12C complex. These findings indicate that the Q31H substitution enhances the mechanical stability of TCR–pMHC interactions under tensile force, thereby strengthening catch-bond behavior.

**Figure 6.**
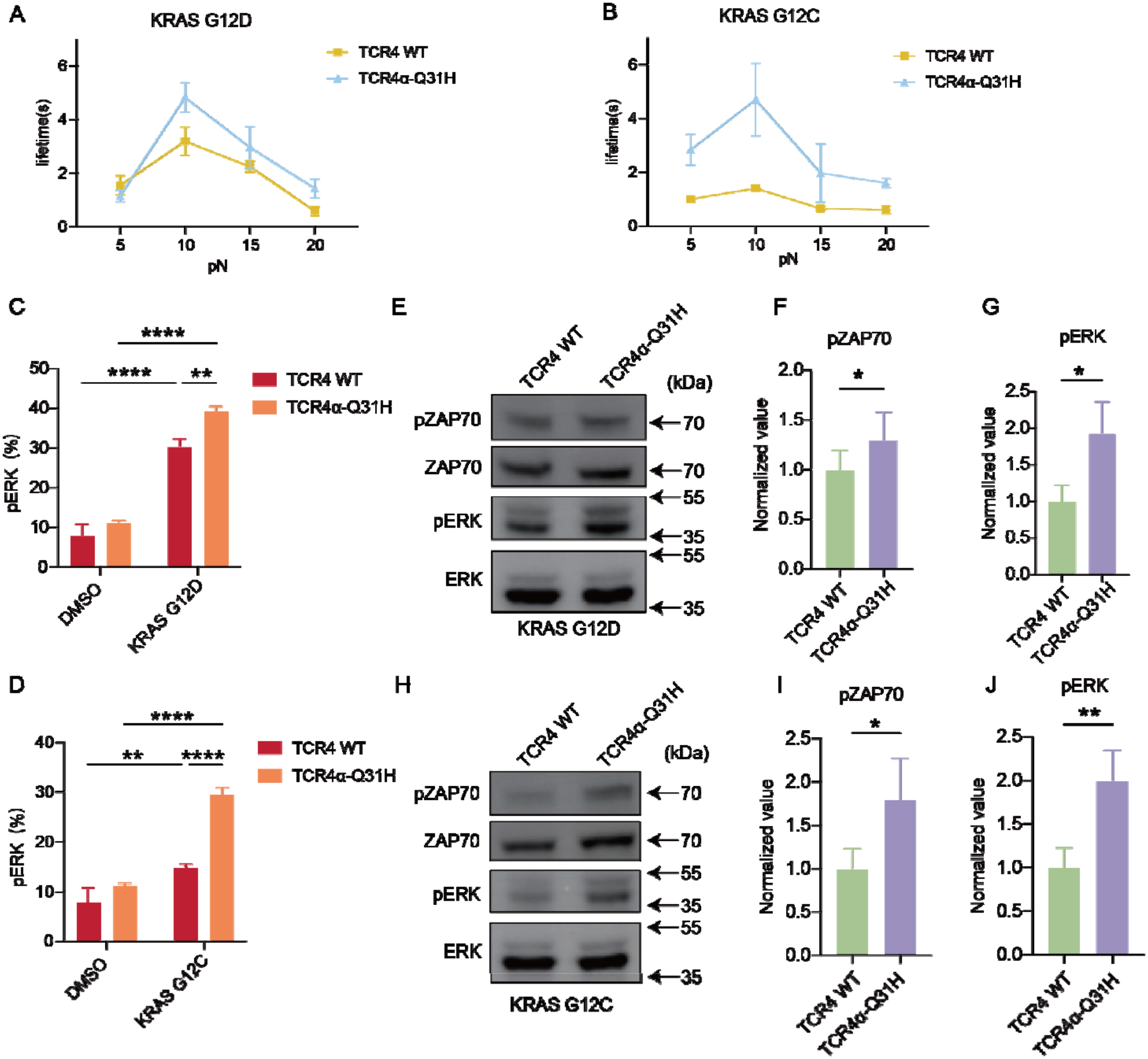
Mechanism of KRAS neoantigen recognition by mechano-sensitized TCRs. (A, B) Force-dependent TCR–pMHC bond lifetimes of TCR4 WT and TCR4α-Q31H interacting with HLA-A11:01–KRAS-G12D (A) or HLA-A11:01–KRAS-G12C (B) complexes, measured using single-molecule optical tweezers under applied forces of 5, 10, 15, and 20 pN. (C, D) Flow cytometric analysis of ERK phosphorylation in T cells expressing TCR4 WT or TCR4α-Q31H following stimulation with KRAS-G12D (C) or KRAS-G12C (D) peptides. The percentages of pERK-positive cells are shown. (E–G) Representative Western blots (E) showing phosphorylated ZAP70 (pZAP70) and ERK (pERK), together with their corresponding total protein levels, in TCR4 WT- and TCR4α-Q31H-expressing T cells following KRAS-G12D peptide stimulation. Quantification of normalized pZAP70 (F) and pERK (G) levels is shown. (H–J) Representative Western blots (H) showing pZAP70 and pERK, together with their corresponding total protein levels, in TCR4 WT- and TCR4α-Q31H-expressing T cells following KRAS-G12C peptide stimulation. Quantification of normalized pZAP70 (I) and pERK (J) levels is shown. Data are presented as mean ± SD. Statistical significance was determined using two-way ANOVA for flow cytometric analysis (C, D) and a two-tailed paired Student’s t-test for Western blot quantification (F, G, I, J). n.s., not significant; \**P* < 0.05; \*\**P* < 0.01; \*\*\**P* < 0.001; \*\*\*\**P* < 0.0001.

Subsequently, we examined whether the extended force-dependent interactions between TCR and pMHC correlated with augmented intracellular signaling. Flow cytometric assessment of ERK phosphorylation demonstrated that TCR4α-Q31H elicited a higher percentage of pERK-positive T cells compared to the wild-type TCR4 following stimulation with either KRAS-G12D or KRAS-G12C peptides **(Figures 6C and 6D)**. To further elucidate TCR signaling dynamics, we analyzed the phosphorylation status of ZAP70 and ERK via Western blotting. Upon stimulation with KRAS-G12D, cells expressing TCR4α-Q31H showed elevated phosphorylation levels of both ZAP70 and ERK relative to those expressing TCR4 WT, as corroborated by quantitative immunoblot analyses **(Figures 6E–6G)**. Likewise, stimulation with KRAS-G12C resulted in enhanced phosphorylation of ZAP70 and ERK in TCR4α-Q31H-expressing cells, thereby reinforcing evidence of potentiated proximal and downstream TCR signaling pathways **(Figures 6H–6J)**.

Taken together, these results indicate that the TCR4α-Q31H variant displays extended force-dependent binding interactions with KRAS-G12D and KRAS-G12C peptide-MHC complexes, which are correlated with augmented intracellular phosphorylation signaling. This evidence substantiates a mechanistic link between the reinforced TCR–pMHC catch-bond dynamics and the heightened antigen-driven T-cell activation observed subsequent to mechano-sensitization engineering.

To facilitate the biophysical characterization of TCR4–pMHC interactions, recombinant HLA-A11:01–KRAS-G12D and HLA-A11:01–KRAS-G12C complexes were expressed and purified. The integrity and purity of both pMHC complexes were validated through size-exclusion chromatography and gel electrophoresis, while streptavidin-shift assays confirmed their biotinylation, thereby establishing their suitability for optical tweezer-based catch-bond analyses **(Figures S5A and S5B)**. Concurrently, soluble recombinant TCR4 wild-type (WT) and TCR4α-Q31H variants were expressed and purified. The successful isolation of these TCR proteins was corroborated by size-exclusion chromatography and electrophoretic assessments, providing the requisite reagents for ensuing TCR–pMHC affinity measurements **(Figures S5C and S5D)**.

Given the higher activation observed for the TCR4α-Q31H mutant, we next examined the structural basis of this difference using the AlphaFold3 (AF3)-predicted models. We first examined the overall buried surface area (BSA) at the CDR3–peptide interface in the four AF3-predicted models **(Figure S6A)**. Across all complexes, the CDR3β chain consistently contributed a larger buried area than the CDR3α chain. Notably, switching the peptide from G12D to G12C, or introducing the αQ31H mutation, did not substantially alter the total BSA.

We therefore focused on the local TCR–pMHC interface. In the TCR4α-Q31H–KRAS-G12D complex **(Figure S6B)**, the side chain of H31 mutation does not directly contact HLA-A11; rather, it forms a hydrogen bond with the side chain of βY101. Here, βY101 becomes a primary contact point, forming hydrogen bonds with both the HLA-A11 Q155 side chain and the peptide A5 backbone oxygen. In contrast, in the TCR4 WT–KRAS-G12D complex, αQ31 forms a hydrogen bond with HLA-A11 Q155 through its side chain **(Figure S6C)**. In this model, βY101 also contacts the complex, forming hydrogen bonds with HLA-A11 Q155 and the G7 peptide backbone. For the KRAS G12C peptide, the αQ31H mutant maintained a similar binding pattern. In the TCR4α-Q31H–KRAS-G12C complex, H31 again does not directly contact the pMHC, while βY101 forms hydrogen bonds with the HLA-A11 Q155 side chain and the backbone oxygens of peptide residues A5 and C6 **(Figure D)**, suggesting that the αQ31H mutant adopts a comparable binding mode toward both peptides.

The TCR4 WT, however, showed a different mode of peptide recognition when bound to KRAS G12C. In the TCR4 WT–KRAS-G12C complex **(Figure S6E)**, the αQ31 side chain forms a hydrogen bond with the side chain oxygen of peptide V3. In addition, the βY101 side chain oxygen forms three hydrogen bonds in this model, one with the HLA-A11 Q155 side chain and the other two with the peptide backbone oxygens of G7 and A5. Consistent with its largest CDR3β–peptide interface area among the four models **(Figure A)**,this complex exhibits a relatively extended network of βY101-peptide contacts. Notably, compared to their respective KRAS-G12D complexes **(Figures S6B and S6C)**, both the TCR4 WT and αQ31H TCRs form an additional βY101-peptide backbone hydrogen bond when bound to KRAS G12C **(Figures S6D and S6E)**. This suggests that the G12C peptide itself allows an extended βY101-peptide contact, independent of the αQ31H mutation.

To further explore the structural basis for the enhanced activity of the αQ31H mutant, we examined the neighboring regions within the CDR3α loop. In both the TCR4α-Q31H–KRAS-G12D **(Figure S6F)** and TCR4α-Q31H–KRAS-G12C **(Figure S6G)** complexes, we observed a specific hydrogen-bond interaction that is absent in the WT models: the main chain oxygen of αY92 forms a hydrogen bond with the side chain oxygen of N66. This additional contact is consistently present in the mutant complexes regardless of the peptide variant. Because αQ31 and αY92 lie in adjacent loops (CDR1α and CDR3α, respectively), the Q31H substitution may subtly adjust the CDR3α conformation. This localized rearrangement may rigidify or favorably orient the CDR3α loop, potentially allowing the αY92–N66 hydrogen bond to form. Because N66 lies in the MHC α1 domain, this contact could provide a cross-domain anchor that may help stabilize the TCR-pMHC complex, which could contribute to the enhanced activation of the TCR4α-Q31H.

On summary, we found that the overall TCR-pMHC interface area remained largely unchanged by either the peptide G12D/G12C variation or the αQ31H mutation. Instead, the αQ31H mutant showed local interaction changes rather than increased interface area. These changes may underlie the enhanced activation of the TCR4α-Q31H.

### *In vivo* Anti-Tumor Immunity Mediated by KRAS Neoantigen-Specific Mechano-Sensitized TCRs

To assess the in vivo antitumor efficacy of the mechano-sensitized TCR4α-Q31H variant, murine tumor models were established using CL-40 (KRAS-G12D) and NCI-H2030 (KRAS-G12C) cell lines. The therapeutic performance of T cells engineered with either wild-type TCR4 (TCR4 WT) or the TCR4α-Q31H variant was subsequently compared.

Initially, the therapeutic efficacy of the engineered TCR-T cells was evaluated in the CL-40 tumor model **(Figure 7A)**. Tumor-bearing mice received treatments of PBS, TCR4 WT T cells, or TCR4α-Q31H T cells, and tumor progression was monitored longitudinally. Both TCR4 WT and TCR4α-Q31H treatments significantly delayed tumor growth relative to the PBS control, with the Q31H variant eliciting a more substantial reduction in tumor volume **(Figure 7B)**. Importantly, during the later stages of observation, the Q31H-treated cohort consistently exhibited lower mean tumor volumes compared to the TCR4 WT group, suggesting that the enhanced antigen sensitivity conferred by the Q31H mutation may facilitate superior tumor control in vivo. Throughout the treatment period, body weights remained stable across all groups, indicating an absence of treatment-related toxicity **(Figure 7C)**. Analysis of individual tumor growth trajectories revealed inter-subject variability within each treatment group; however, an overall trend toward attenuated tumor progression was evident following TCR4α-Q31H administration **(Figures 7D–7F)**.

**Figure 7.**
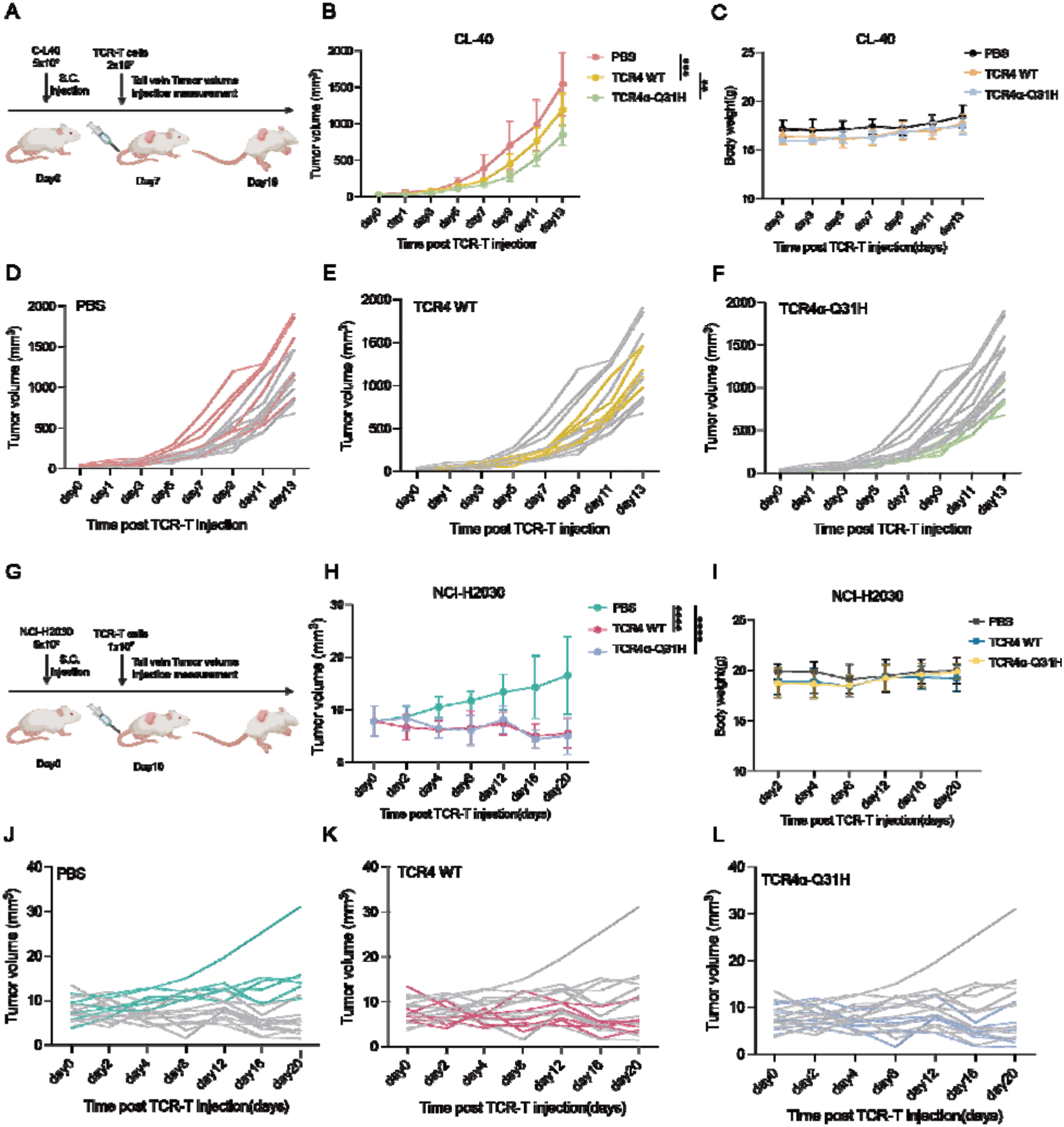
Anti-tumor immunity by KRAS neoantigen-specific mechano-sensitized TCRs in vivo. (A) Schematic illustration of the experimental workflow for evaluating the anti-tumor efficacy of TCR-T cells in the CL-40 tumor model. (B) Tumor growth curves of CL-40 tumor-bearing mice treated with PBS (n = 6), TCR4 WT (n = 6), or TCR4α-Q31H T cells (n = 5). (C) Body weight changes of CL-40 tumor-bearing mice following the indicated treatments. (D–F) Individual tumor growth curves of mice treated with PBS (D), TCR4 WT (E), or TCR4α-Q31H T cells (F). (G) Schematic illustration of the experimental workflow for evaluating TCR-T cell efficacy in the NCI-H2030 tumor model. (H) Tumor growth curves of NCI-H2030 tumor-bearing mice treated with PBS(n = 6), TCR4 WT(n = 6), or TCR4α-Q31H T cells (n = 6). (I) Body weight changes of NCI-H2030 tumor-bearing mice following the indicated treatments. (J–L) Individual tumor growth curves of NCI-H2030 tumor-bearing mice treated with PBS (J), TCR4 WT (K), or TCR4α-Q31H T cells (L). Data are presented as mean ± SD. Each mouse represents an independent biological replicate (CL-40: PBS, n = 6; TCR4 WT, n = 6; TCR4α-Q31H, n = 5; NCI-H2030: n = 6 per group). Statistical significance in (B) and (H) was determined by two-way repeated-measures ANOVA. n.s., not significant; \**P* < 0.05; \*\**P* < 0.01; \*\*\**P* < 0.001; \*\*\*\**P* < 0.0001.

To further investigate the therapeutic potential of TCR4α-Q31H against an alternative KRAS mutation, an NCI-H2030 tumor model harboring KRAS-G12C was employed **(Figure 7G).** Unlike the progressive tumor growth observed in PBS-treated controls, both TCR4 WT and TCR4α-Q31H T-cell treatments effectively constrained tumor expansion throughout the observation period **(Figure 7H)**. Tumor volumes remained relatively stable in both TCR-T treatment groups, whereas tumors in the PBS cohort exhibited gradual enlargement. No significant differences in body weight were detected among the treatment groups **(Figure 7I)**. Consistent with these findings, individual tumor growth curves indicated that the majority of mice receiving either TCR4 WT or TCR4α-Q31H T cells maintained controlled tumor growth, whereas increased tumor progression was observed in a subset of PBS-treated animals **(Figures 7J–7L)**.

Collectively, these results demonstrate that TCR4-engineered T cells exhibit antitumor activity against tumors harboring KRAS-G12D and KRAS-G12C mutations in vivo. Notably, the mechano-sensitized TCR4α-Q31H variant conferred enhanced tumor growth suppression in the CL-40 model while maintaining antitumor efficacy comparable to TCR4 WT in the NCI-H2030 model. These findings underscore the therapeutic potential of TCR4α-Q31H for targeting tumors with distinct KRAS mutations.

## Discussion

KRAS mutations are prevalent in various cancers, and small-molecule inhibitors targeting the KRAS-G12C mutation have received regulatory approval. Nonetheless, effectively targeting KRAS mutations remains a significant challenge, with numerous unresolved issues. The development of small molecules aimed at KRAS-G12D and KRAS-G12V mutations has proven particularly difficult. Moreover, cancer cells may acquire resistance to these small-molecule therapies by activating alternative signaling pathways, thereby circumventing their dependence on KRAS mutations. To address these limitations, T cell receptor-engineered T cells (TCR-T) targeting KRAS neoantigens present a promising alternative. In this context, KRAS neoantigens serve as molecular “identification markers” that enable TCR-T cells to specifically recognize and eliminate cancer cells. Importantly, TCR-T therapy does not require the KRAS mutation to be essential for tumor progression, provided that the relevant KRAS neoantigens are expressed by the cancer cells.

KRAS mutations are heterogeneous, encompassing variants such as KRAS-G12C, G12D, G12V, and G13D. The presentation of KRAS neoantigens is influenced by the human leukocyte antigen (HLA) genotype, as different HLAs present distinct epitope sequences, which in turn affect TCR specificity. Consequently, the patient population amenable to treatment with any single KRAS neoantigen-HLA combination is limited, potentially discouraging pharmaceutical investment in multiple KRAS neoantigen-specific TCR-T development pipelines. Although small-molecule inhibitors have been extensively investigated for pan-KRAS mutation targeting, there remains a critical need for a pan-KRAS TCR-T therapy capable of addressing a broader patient cohort with a single therapeutic agent.

In the present study, we identified a bispecific TCR, designated TCR4, which recognizes both KRAS-G12C and KRAS-G12D neoantigens. Notably, TCR4 does not cross-react with wild-type KRAS or the KRAS-G12V variant. Through mechano-sensitization via histidine scanning mutagenesis, we demonstrated that a single histidine substitution at position Q31 of the TCR4 α-chain significantly enhanced TCR signaling strength. Both TCR4 and its mechano-sensitized variant effectively mediated cytotoxicity against KRAS-G12C-positive lung cancer cells and KRAS-G12D-positive colorectal cancer cells in vitro and in vivo, without exhibiting off-target toxicity or alloreactivity. These findings establish that a bispecific TCR can simultaneously target two distinct KRAS neoantigens without eliciting unintended off-target effects. This study addresses the existing gap in pan-KRAS TCR-T cell therapies and suggests that multi-specific TCRs can be engineered to target multiple KRAS mutations while maintaining specificity and avoiding cross-reactivity with wild-type KRAS or other self-peptides. This specificity is underpinned by robust biochemical, biophysical, and structural mechanisms that enable discrimination between KRAS point mutations and wild-type or other mutant KRAS forms.

However, a limitation of this study is that TCR4 and its variants did not recognize the KRAS-G12V neoantigen, which is prevalent in numerous cancers. Attempts to engineer TCR4 into a tri-specific receptor targeting KRAS-G12C/D/V resulted in variants that, while tri-specific, also exhibited undesirable reactivity toward wild-type KRAS. Thus, it remains uncertain whether TCR4 can serve as a suitable scaffold for tri-specific TCR engineering targeting KRAS-G12C/D/V. Future research should focus on identifying pan-KRAS TCRs capable of recognizing KRAS-G12C/D/V neoantigens without off-target toxicity. Additionally, multi-specific TCRs should be further evaluated and optimized for recognition of KRAS-G12C/D/V presented by both HLA-A11 and HLA-A3 alleles, given that these HLAs present identical KRAS-G12C/D/V epitopes. Moreover, engineering efforts could extend to TCR recognition of both 9-mer and 10-mer KRAS neoantigen peptides, as well as KRAS-G13 neoantigens. Consequently, an open and compelling question is whether engineered TCRs can achieve specificity for more than ten distinct KRAS neoantigen-HLA complexes. Success in this endeavor would not only have substantial clinical implications but also provide a valuable model system for structural studies of TCR-peptide-MHC recognition.

## Materials and methods

### Cells

SKW3 was purchased from DSMZ.K562 was purchased from the American Type Culture Collection (ATCC).CL-40 was purchased from ZQXZBIO.NCI-H2030, SK-MeL-28, PANC-1 and MIA PaCa-2 were purchased from the National Collection of Authenticated Cell Cultures.LS180 was purchased from STEM RECELL.Jurkat was provided by Chenqi Xu lab.Expi293F was purchased from Thermo Fisher. NCI-H358 was purchased from HyCyte.AsPC-1 and SK-MeL-5 were purchased from Procell.LentiX was purchased from TaKaRa.

SKW3, Jurkat, K562, NCI-H2030, NCI-H358 and AsPC-1 cell lines were cultured in complete RPMI 1640 (Gibco, Cat# C11875500BT) supplemented with 10% FBS (Excell, Cat# FSD500) and 1% penicillin-streptomycin (BBI, Cat# E607011-0100). LentiX, SK-MeL-5,SK-MeL-28,LS180,PANC-1 and MIA PaCa-2 were cultured in complete DMEM (Gibco, Cat# C11995500BT) supplemented with 10% FBS and 1% penicillin-streptomycin. Expi293F cell line was cultured in 293F Hi-exp medium (OPM, Cat# AC601501). CL-40 cell line was cultured in complete DMEM supplemented with 20% FBS and 1% penicillin-streptomycin.

### Animals

6- to 8-week-old female NOD.Cg-PrkdcscidIL 2rgtm1Sug/JicCrl (NOG) mice (#408) (Beijing VitalRiver Laboratory Animal Technology) were used for in vivo study. Animals were maintained in the animal facility of Center for Excellence in Molecular Cell Science, Chinese Academy of Sciences. All study protocols were approved by the Institutional Animal Care and Use Committee (IACUC) of Center for Excellence in Molecular Cell Science, Chinese Academy of Sciences.

### TCR discovery

Antigen-specific TCRs were identified using a previously described in vitro stimulation and expansion approach with minor modifications (Rollins et al., 2020). Peripheral blood mononuclear cells (PBMCs) from HLA-matched healthy donors were obtained from Milecell Bio (China). Monocyte-derived dendritic cells (DCs) were generated in the presence of GM-CSF (PeproTech, Cat# 300-03) and IL-4 (PeproTech, Cat# 200-04), followed by maturation with TNF-α (R&D Systems, Cat# 210-TA), IL-1β (R&D Systems, Cat# 201-LB), IL-6 (R&D Systems, Cat# 206-IL), and prostaglandin E2 (PGE2; PeproTech, Cat# 3632464). Mature DCs were loaded with the KRAS-G12D peptide, irradiated, and co-cultured with magnetically purified autologous CD8⁺ T cells. IL-21 (R&D Systems, Cat# 8879-IL) was supplemented during T cell priming, followed by IL-2 (PeproTech, Cat# 200-02), IL-7 (R&D Systems, Cat# 207-IL), and IL-15 (R&D Systems, Cat# 247-ILB-005) to promote T cell expansion. After two rounds of antigen-specific stimulation, CD8⁺ T cells positive for the corresponding peptide-MHC (pMHC) dextramers were isolated by fluorescence-activated cell sorting (FACS). Single-cell libraries were constructed using the 10x Genomics platform according to the manufacturer’s instructions. Sequencing and bioinformatics analysis were performed by Genergy Biotechnology (Shanghai, China) to identify paired TCR α- and β-chain sequences.

### Establishment of SKW3 T cell line and K562 antigen-presenting cell line

6×10^5^ lenti-X cells were seeded in 6-well plate with 2 mL completed DMEM medium. Next day, 750 ng pHR-TCR or pHR-HLA-A11-mCherry,500 ng psPAX(Addgene, Cat# 12260), and 250 ng pMD2G (Addgene, Cat# 12259) were mixed with 4.5 μL Polyetherimide (PEI 1 mg/mL, KyforaBio, Cat# 24765-100) and 100 μL Opti-MEM (Gibco, Cat# 31985070). The mixture was vortexed and rested at room temperature for 20 min. The supernatant of lenti-X cell culture was replaced with 2 mL fresh completed RPMI medium. The DNA/PEI/Opti-MEM mixture was added into the lenti-X culture drop wisely. The lenti-X cells were cocultured at 37°C, 5% CO2 for 48 hours.The lentivirus supernatant was collected and filtered through 0.45 μm strainer to remove cell debris. 4 mL lentivirus supernatant were added into 1×10^6^ SKW3 cells or K562 cells,respectively,and cultured at 37°C, 5% CO2 for 48 hours. The expression of TCR on SKW3 cells was detected by anti-TCR staining, while the expression of HLA-A11-mCherry in K562 cells was assessed by mCherry fluorescence. Both were analyzed by flow cytometry (Thermo Fisher Attune).

### TCR activation assay on SKW3 T cell line

Antigen-presenting cells (APCs) used in this paper were K562-HLA-A*11:01-mcherry. APCs were pulsed with titrated peptides (Genscript) and cultured at 37°C, 5% CO2 for 3 hours. APCs were washed with cRPMI once to remove excess peptides. For CD69 measurement, 1×10^5^ APCs were cocultured with 1×10^5^ TCR-SKW3 T cells at 37°C, 5% CO2 for 14 hours. Cells were stained with anti-CD69 (Biolegend, Cat# 310910) and analyzed by flow cytometry.

### Production of primary TCR-T cells

Human peripheral blood mononuclear cells (PBMCs) were activated with Dynabeads Human T-Activator CD3/CD28 (Thermo Fisher Scientific, Cat# 11132D) at a bead-to-cell ratio of 1:1 in complete X-VIVO 15 medium (Lonza, Cat# 04-418Q) containing 10% FBS and supplemented with 2 mM L-glutamine (Gibco, Cat# A2916801), 1 mM sodium pyruvate (Beyotime, Cat# C0331-100ml), 1× non-essential amino acids (NEAA; Gibco, Cat# 11140050), 55 μM 2-mercaptoethanol (Gibco, Cat# 21985023), and 100 IU/mL IL-2 (Novoprotein, Cat# C013-10ug).Lentiviral supernatants encoding the indicated TCRs were collected at 48 and 72 h after transfection, pooled, clarified by centrifugation, and filtered through a 0.45 μm filter. Lentiviral particles were concentrated by polyethylene glycol precipitation (PEG 8000, Cat# 89510-250G-F), recovered by centrifugation, and resuspended in complete X-VIVO 15 medium. PBMCs were transduced with the concentrated lentiviruses. At 48 h after lentiviral transduction, the Dynabeads were removed, and the cells were maintained and expanded in complete X-VIVO 15 medium supplemented with IL-2. The expression of introduced TCRs was detected by staining with APC anti-mouse TCRβ antibody (BioLegend, Cat# 109212) and analyzed by flow cytometry (Attune, Thermo Fisher Scientific).

### Cytokine assay

For intracellular cytokine staining, 5×10^4^ TCR-T cells were co-cultured in 96 well plates with CL-40 or NCI-H2030 at 1:1 ratio, then incubated at 37°C and 5% CO2 in completed X-VIVO 15 medium containing protein transport inhibitor (1:1000, BD GolgiPlug, Cat# 555029). Following 6-7 h incubation, cells were stained with anti-CD8 BV421 (Biolegend, Cat# 562428), anti-TCRβ APC. Then, intracellular staining [anti-TNF PE-Cy7(Biolegend, Cat# 502930)] was performed using IC fixation buffer (invitrogen, Cat# 00-8222-49) and permeabilization buffer (Invitrogen, Cat# 00-8333-56) according to manufacturer instructions. Cells were analyzed by flow cytometry.

### Killing assay

For cytotoxicity experiments, CL-40 or NCI-H2030 target cells were labeled with CFSE (BioLegend, Cat# 423801) and seeded in 96-well plates at 5 × 10 cells per well. Target cells were co-cultured with TCR-T cells at effector-to-target (E:T) ratios of 0:1, 1:1, 2:1, 4:1, 8:1, and 10:1 in complete X-VIVO 15 medium for 24 h at 37°C with 5% CO₂. Following co-culture, cells were harvested and stained with Fixable Viability Dye eFluor™ 780 (Thermo Fisher Scientific, Cat# 65-0865-18; 1:1000 dilution). Cells were analyzed by flow cytometry, and the number of viable target cells (CFSE⁺eFluor 780⁻) was quantified to evaluate TCR-T cell-mediated cytotoxicity.

### Off-target toxicity screening

Alanine/glycine (A/G) scanning was performed to determine the fine specificity of the TCR by measuring CD69 upregulation. A peptide recognition motif was generated using 20% of the target peptide reactivity as a cutoff. ScanProsite (https://prosite.expasy.org/cgi-bin/prosite/scanprosite/) was used to search the UniProtKB human protein database with the motif to identify potential off-target peptides. Potential off-target peptides were synthesized and tested in peptide-pulsing assays, and CD69 upregulation was analyzed by flow cytometry.

### Alloreactivity screening

A panel of human tumor cell lines was used to assess the alloreactivity of TCR4 TCR-engineered T cells. The KRAS G12D/G12C expression status and HLA-A*11:01 status of each cell line were confirmed prior to the assay. Target cells were pulsed with the indicated peptide at 10^-4^ M and co-cultured with TCR4 TCR-engineered T cells at an effector-to-target ratio of 1:1 for 12 h. T-cell activation was then evaluated by flow cytometric analysis of CD69 expression on mouse TCRβ-positive T cells.

### Catch bond measurement

Double-stranded DNA handles (∼3,500 bp) bearing digoxigenin (DIG) and amino (NH₂) modifications at opposite ends were generated by PCR using terminally modified primers. Following purification, monomeric streptavidin (SA) was covalently conjugated to the amino-modified ends of the DNA handles via glutaraldehyde-mediated coupling. The resulting SA-functionalized DNA handles were purified by desalting to remove unreacted reagents.

Anti-DIG-coated polystyrene beads (DIGP-08-2, 0.7–0.9 μm diameter; Spherotech) were washed twice with PBS containing 0.02% Tween-20 (PBST) and incubated with SA-functionalized DNA handles for 1 h at room temperature. After three washes with PBST, the beads were incubated with biotinylated HLA-A*11:01 complexes presenting either KRAS-G12D or KRAS-G12C mutant peptides for 30 min at room temperature, allowing immobilization of the peptide–MHC (pMHC) complexes through streptavidin–biotin interactions. Residual binding sites were blocked by incubation with biotinylated bovine serum albumin (biotin-BSA) for an additional 30 min. The functionalized beads were washed twice with PBST and diluted 10-fold before measurement. Beads presenting KRAS-G12D or KRAS-G12C pMHC complexes were prepared separately for the corresponding TCR–pMHC bond lifetime measurements.

Glass coverslips were sonicated for 5 min in an ethanolic NaOH solution (approximately 5 M, prepared with 30 g NaOH in 150 mL absolute ethanol), thoroughly rinsed with ethanol and deionized water, and air-dried. The coverslips were subsequently coated with 1.5% poly-L-lysine for 1 h at room temperature and assembled into flow chambers. SKW3 cells expressing either TCR4 wild-type (TCR4 WT) or the histidine-engineered variant TCR4α-Q31H were harvested during logarithmic growth and resuspended at approximately 2 × 10 cells/mL. A 40 μL aliquot of the cell suspension was introduced into each flow chamber and incubated at 37°C for 10 min to allow cell adhesion. The chambers were then washed with 40 μL Dulbecco’s phosphate-buffered saline (DPBS), followed by the addition of 20 μL pMHC-coated bead suspension.

Force-dependent bond lifetimes between TCR4 WT or TCR4α-Q31H and KRAS-G12D–HLA-A*11:01 or KRAS-G12C–HLA-A*11:01 complexes were measured using a C-Trap optical tweezers system (LUMICKS) with a single-molecule measurement approach on isolated cells (SMSC). Four TCR–pMHC interactions were examined: TCR4 WT–KRAS-G12D, TCR4 WT–KRAS-G12C, TCR4α-Q31H–KRAS-G12D, and TCR4α-Q31H–KRAS-G12C. All measurements were performed at room temperature in DPBS.

Individual pMHC-coated beads were captured in an optical trap and brought into contact with immobilized SKW3 cells expressing the corresponding TCR to facilitate TCR–pMHC binding. The typical contact duration was approximately 10 s, with contact conditions optimized for each TCR–pMHC pair. Following bond formation, the sample stage was displaced relative to the optical trap to apply tensile force to the TCR–pMHC interaction. The force was increased to a predefined setpoint and maintained using force-clamp feedback control until bond rupture. Bond lifetimes were measured at nominal forces of 5, 10, 15, and 20 pN, and the corresponding force–time traces were recorded. Only one bond lifetime was measured per cell, with a different cell used for each measurement. Three independent experiments were performed.

Force–time traces were analyzed using Lakeview software (version 1.4.2; LUMICKS). Bond lifetime was defined as the duration between the establishment of a stable force plateau at the target force and subsequent bond rupture, indicated by an abrupt decrease in the measured force. The initial force-loading phase was excluded from the analysis. Force-dependent bond lifetime curves were generated by plotting the measured bond lifetimes against the applied forces for each TCR–pMHC pair. The bond lifetimes of TCR4 WT and TCR4α-Q31H were compared separately for KRAS-G12D and KRAS-G12C to evaluate the effects of histidine engineering on the force-dependent dissociation kinetics and catch-bond behavior of the two neoantigen-specific interactions.

### Protein production of TCR and pMHC in Expi293

The extracellular domains (ECDs) of TCR α- and β-chains were cloned into the pD649 expression vector (Addgene, Cat# 156886), with a basic leucine zipper fused to TCRα and an acidic leucine zipper fused to TCRβ to facilitate heterodimer formation. The pMHC construct was designed as a single-chain trimer consisting of peptide-(G_4_S)_3_-β2-microglobulin-(G_4_S)_4_-MHC ECD and cloned into the same vector backbone. Expi293F cells were cultured in 293F Hi-exp medium (Opm Biosciences, China) at 37 °C under 5% CO₂ with shaking at 120 rpm. When the cell density reached approximately 2 × 10 cells/mL, 150 μg each of pD649-TCRα and pD649-TCRβ plasmids was mixed in 15 mL Opti-MEM, while 900 μL PEI (1 mg/mL) was separately diluted in another 15 mL Opti-MEM. The two solutions were combined, incubated at room temperature for 20 min, and added to 300 mL of Expi293F culture containing approximately 6 × 10^8^ cells. At 24 h post-transfection, 1.5 mL enhancer 1 (1.4 M sodium propionate; Adamas, Cat# 01592575) and 300 μL enhancer 2 (200 mM valproic acid; Sparkjade, Cat# SJ-MN0055-500 mg) were added, followed by an additional 72 h of culture. The culture supernatant was collected by centrifugation at 400 × g for 5 min and mixed with an equal volume of PBS. Ni-NTA resin (15 mL; Solarbio, Cat# P2010-100 mL) and 6 mL of 2 M Tris buffer (pH 7.2) were added, and the mixture was incubated at 4 °C overnight. The resin was transferred to a gravity-flow column, washed with 225 mL HBS buffer (100 mM HEPES, 1.5 M NaCl, pH 7.2) containing 10 mM imidazole (Sangon, Cat# A600277-0500), and eluted with 20 mL HBS buffer containing 300 mM imidazole. The eluate was concentrated and buffer-exchanged into HBS using an Amicon centrifugal concentrator, followed by desalting with Pierce Polyacrylamide Spin Desalting Columns (7-kDa molecular weight cutoff; Thermo Scientific, Cat# 89849). The final protein concentration was determined using a NanoDrop spectrophotometer.

### Expression of pMHC by inclusion body

The MHC extracellular domain (ECD) and β2-microglobulin (β2m) sequences were individually cloned into pET28a expression vectors (Addgene, Cat# 69864-3) and transformed into Rosetta (DE3) competent cells (WEIDI, Cat# EC1014S). Transformants were cultured on agar plates at 37 °C overnight, and a single colony was inoculated into 10 mL LB medium and grown overnight at 37 °C with shaking at 225 rpm.

The culture was transferred into 1 L fresh LB medium and grown until the OD_600_reached 0.6. Protein expression was induced with 1 mL of 1 M IPTG (Sangon, Cat# A420415) at 37 °C for 3 h. Bacterial cells were harvested by centrifugation at 6,000 × g for 20 min and resuspended in 35 mL lysis buffer containing 50 mM Tris-HCl (pH 8.0), 100 mM NaCl, 1 mM DTT, 5% Triton X-100, and 1 mM EDTA. The suspension was sonicated in an ice-water bath using four cycles of 2 min sonication followed by 2 min rest, and centrifuged at 7,500 rpm for 20 min; this washing procedure was repeated twice. The pellet was subsequently resuspended in 50 mL washing buffer containing 50 mM Tris-HCl (pH 8.0), 100 mM NaCl, and 1 mM EDTA, sonicated using the same procedure, and centrifuged at 7,500 rpm for 15 min, with this step repeated once. The resulting inclusion body pellet was solubilized in buffer containing 8 M urea, 50 mM Tris-HCl (pH 8.0), 10 mM EDTA, and 10 mM DTT, followed by rotation at 4 °C overnight. Insoluble debris was removed by centrifugation at 6,000 × g for 30 min. The supernatant containing solubilized inclusion body proteins was collected, and protein concentration was measured using a NanoDrop spectrophotometer. Protein expression was evaluated by SDS-PAGE (Beyotime, Cat# P0012AC).

### Refolding of pMHC

Refolding was performed in 1 L buffer containing 100 mM Tris (pH 8.0), 400 mM arginine (Sangon, Cat# A600206-0500), 5 M urea, 0.5 mM oxidized glutathione (Sangon, Cat# A610228-0005), 5 mM reduced glutathione (Sangon, Cat# A100399-0005), and 2 mM EDTA. Peptide (10 mg) was dissolved in DMSO and added to the refolding buffer. After 1 h of mixing, 30 mg of MHC heavy-chain inclusion bodies and 30 mg of β2m inclusion bodies were added dropwise, followed by another hour of stirring. The refolding solution was dialyzed against 10 L of 10 mM Tris buffer (pH 8.0), with buffer replacement every 12 h for a total of four changes. DEAE-cellulose resin (Santa Cruz Biotechnology, Cat# sc-211213) was equilibrated with the same Tris buffer, and the refolded protein solution was passed through the resin twice by gravity flow. The pMHC protein was eluted with 30 mL of 10 mM Tris buffer (pH 8.0) containing 0.5 M NaCl, concentrated by centrifugation at 4,000 × g for 20 min, and buffer-exchanged into 10 mM Tris buffer (pH 8.0). Biotinylation was performed when required, followed by further purification using size-exclusion chromatography and ion-exchange chromatography.

### Phospho-flow cytometry

Antigen-presenting cells (APCs) used in this paper were K562-HLA-A*11:01-mcherry. APCs were pulsed with titrated peptides (Genscript) and cultured at 37°C, 5% CO2 for 3 hours. APCs were washed with cRPMI once to remove excess peptides. For pERK measurement, 1×10^5^ APCs were cocultured with 1×10^5^ TCR-Jurkat T cells at 37°C, 5% CO2 for 10 min. Cells were immediately fixed by Flow Cytometry Fix Buffer (Proteintech, Cat#PF00033-125ML) for 15 min. The cells were washed with FACS washing buffer [PBS+0.5% BSA (Beyotime, Cat# ST023-200g)] and permeabilized with ice-cold methanol for 30 min on ice. The cells were washed with FACS washing buffer twice and stained with anti-pERK (clone 197G2, Cell Signaling Technology, Cat# 4377T) for 1 hour at room temperature with shaking. The cells were analyzed by flow cytometry (Thermo Fisher Attune).

### Western blotting

To prepare phosphorylated Western Blot (WB) samples, K562-HLA-A*11:01 cells were pulsed in a 10 cm dish with peptides at a final concentration of 10^-5^ M for 8 hours. T cells were counted and adjusted to a density of 10 million/mL in serum-free RPMI 1640 medium. Following centrifugation, cells were resuspended in a cell suspension containing K562-HLA-A*11:01 cells (1×10^7^ cells/mL) and centrifuged at 300 g for 1 minute to enhance cell binding. Post-activation at 37°C for a designated period, the reaction was quenched with cold RIPA lysis buffer (Millipore, Cat# 20-188). Cells were lysed using ultrasound, incubated on ice for 30 minutes, and then boiled at 95°C for 15 minutes. For the WB procedure, proteins were resolved on a 12% SDS-PAGE gel and transferred onto a PVDF membrane under constant current of 400 mA for 1 hours. The membrane was blocked with a 5% BSA solution, incubated with the primary antibody at 4°C overnight, followed by incubation with an enzyme-labeled secondary antibody. Protein bands were visualized using ECL reagents and a chemiluminescence imaging system (Tanon).

### Structural prediction and analysis

AlphaFold3 (https://alphafoldserver.com/) was used for the structure prediction of the TCR–pMHC complexes, including the WT and αQ31H TCRs bound to the KRAS G12D and G12C peptides, and HLA-A11^38^. Inputs included the TCR α/β chains, the peptide, and the HLA-A11 sequence. The top-ranked models were used for structural analysis. Buried surface areas at the CDR3α–peptide and CDR3β-peptide interfaces were calculated using PDBe PISA (https://wwwdev.ebi.ac.uk/pdbe/pisa/). Interface residues and hydrogen-bond interactions were inspected and visualized in PyMOL.

### *In vivo* experiment of KRAS-G12D/C bispecific TCR-T cells

CL-40 or NCI-H2030 cells (5×10^6^) were subcutaneously (s.c.) injected into the right flank of female NOG mice (6-8 weeks). After 7 days, the tumor-bearing mice were intravenously (i.v.) injected with PBS or 2×107 TCR-T cells. Tumor volume was measured every 2-3 days using electronic calipers (formula: 0.5 × length (mm) × width (mm) × width (mm)). The experimental design was approved by IACUC (SIBCB-S650-2309-33).

### Data analysis of single-cell RNA sequencing and single-cell TCR sequencing

Raw scRNA-seq and scTCR-seq data were processed using Cell Ranger v10.0.0 with the human GRCh38 reference. Gene expression data were analyzed using Seurat v5.3.0 in R. Cells with 300–6,000 detected genes and less than 15% mitochondrial gene expression were retained. After normalization, 2,000 highly variable genes were selected, followed by PCA, UMAP visualization, and graph-based clustering using the first 13 principal components at a resolution of 0.5. CD8⁺ T-cell subsets were annotated based on canonical marker genes. TCR clonotypes were identified based on Cell Ranger V(D)J assignments and integrated with scRNA-seq data using matched cell barcodes to assess clonotype frequencies and their distribution across CD8⁺ T-cell subsets.

## Acknowledgement

X.Z. is supported by Innovative Drug Research and Development National Science and Technology Major Project (2026ZD1805700), the Strategic Priority Research Program of the Chinese Academy of Science (grant No. XDB0990000), National Natural Science Foundation of China (grant No. 82350107).

## Conflict of interest

We are applying for a patent.

## Author contributions

X.Z., J.L. conceived the project. X.Z., J.L. wrote the manuscript with input from all authors. J.L. did TCR discovery, TCR engineering. J.L., Y.Z. tested anti-tumor functions of TCR-T in vitro and in vivo. L.C., J.C., B.S. did catch bond measurement. M.P did off-target toxicity screening. M.F. did western blotting. L.L. did alloreactivity test, phosphor-flow cytometry, and structural analysis. S.W. did structural analysis. Y.Z. did affinity measurement. F.S., Q.L. provided clinical samples. X.Z. supervised the research. X.Z. obtained the funding.

## Data availability statement

The data that support the findings of this study are available from the corresponding author upon reasonable request.

---

**Figure S1.**
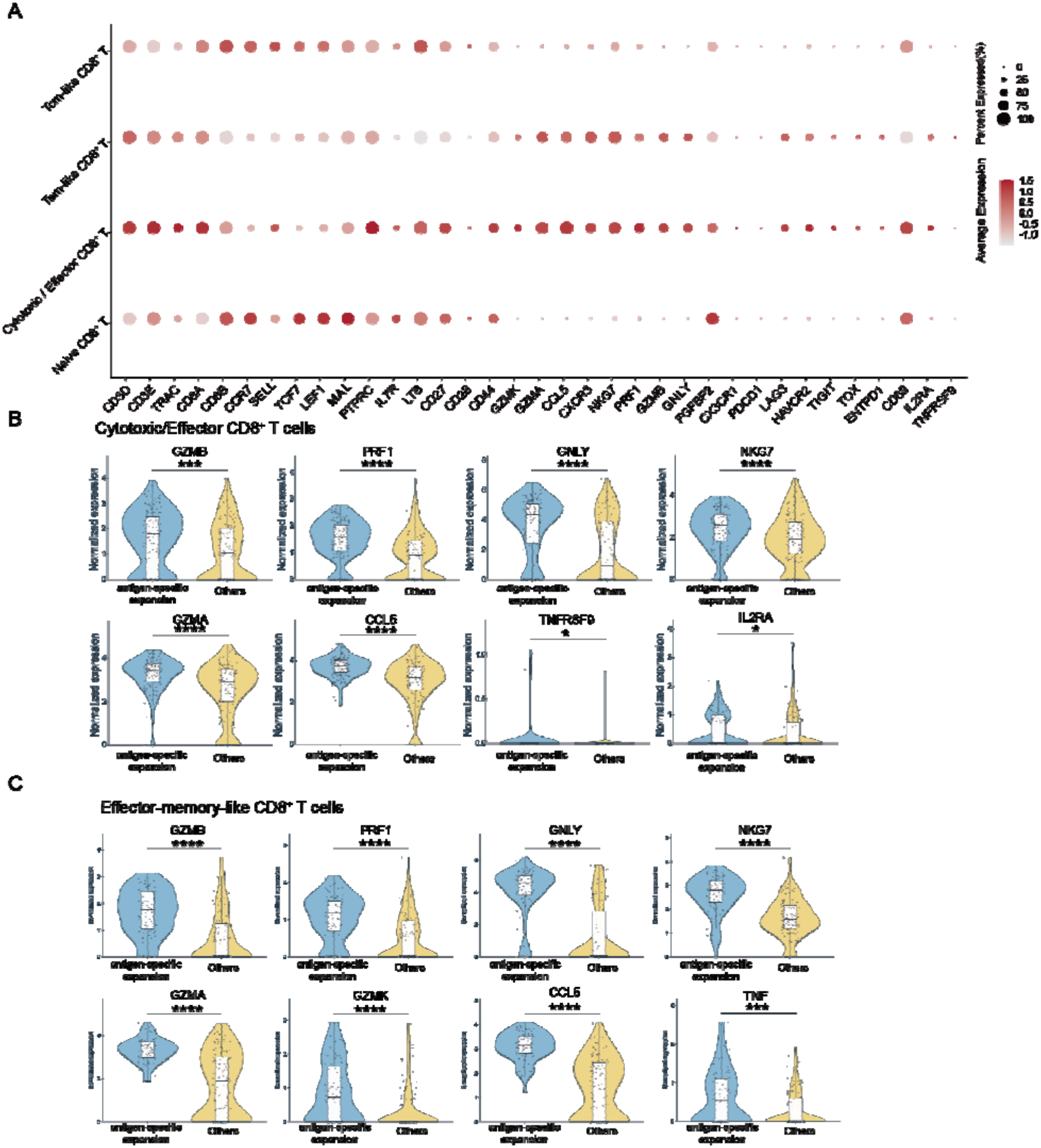
Single-cell transcriptomic characterization of KRAS-G12D reactive TCR clonotypes. (A) Dot plot showing the expression of representative marker genes across CD8⁺ T cell subsets identified by scRNA-seq. (B) Violin plots comparing the expression of activation and cytotoxicity related genes between cells expressing KRAS-G12D reactive TCR clonotypes (TCR3, TCR4, TCR6, and TCR10) and other cells within the cytotoxic/effector CD8⁺ T cell subset. (C) Violin plots showing the same comparison within the effector memory-like CD8⁺ T cell subset.

**Figure S2.**
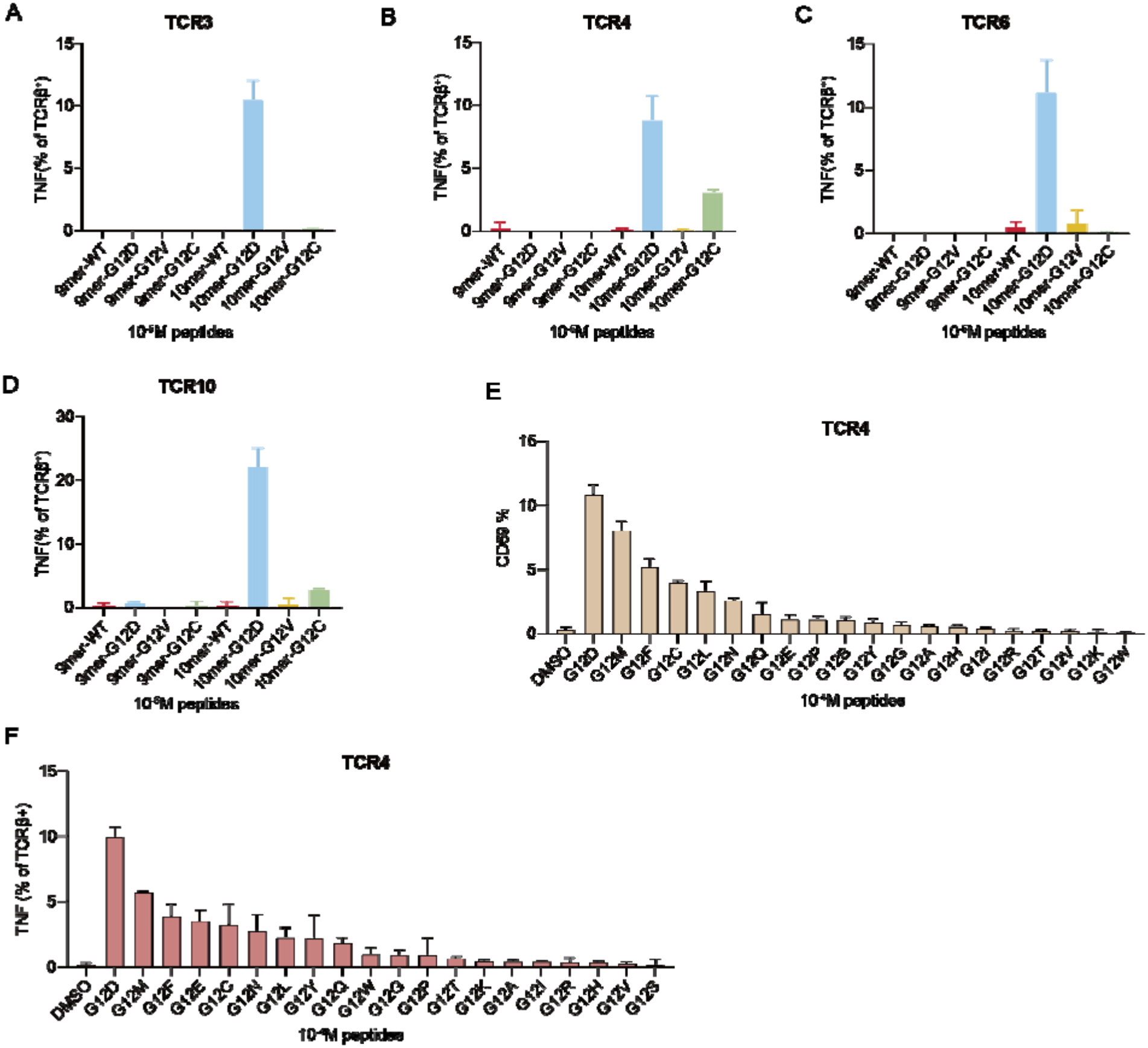
Characterization of KRAS peptide recognition by candidate TCRs. (A–D) TNF frequencies of TCR3 (A), TCR4 (B), TCR6 (C), and TCR10 (D) following stimulation with 9-mer and 10-mer KRAS-WT, G12D, G12V, and G12C peptides at 10⁻▯ M. (E) CD69 expression in TCR4 cells following stimulation with different KRAS-G12 mutant peptides at 10⁻▯ M. (F) TNF expression in TCR4 cells following stimulation with different KRAS-G12 mutant peptides at 10⁻▯ M. Data are presented as mean ± SD of technical triplicates and are representative of three independent experiments.

**Figure S3.**
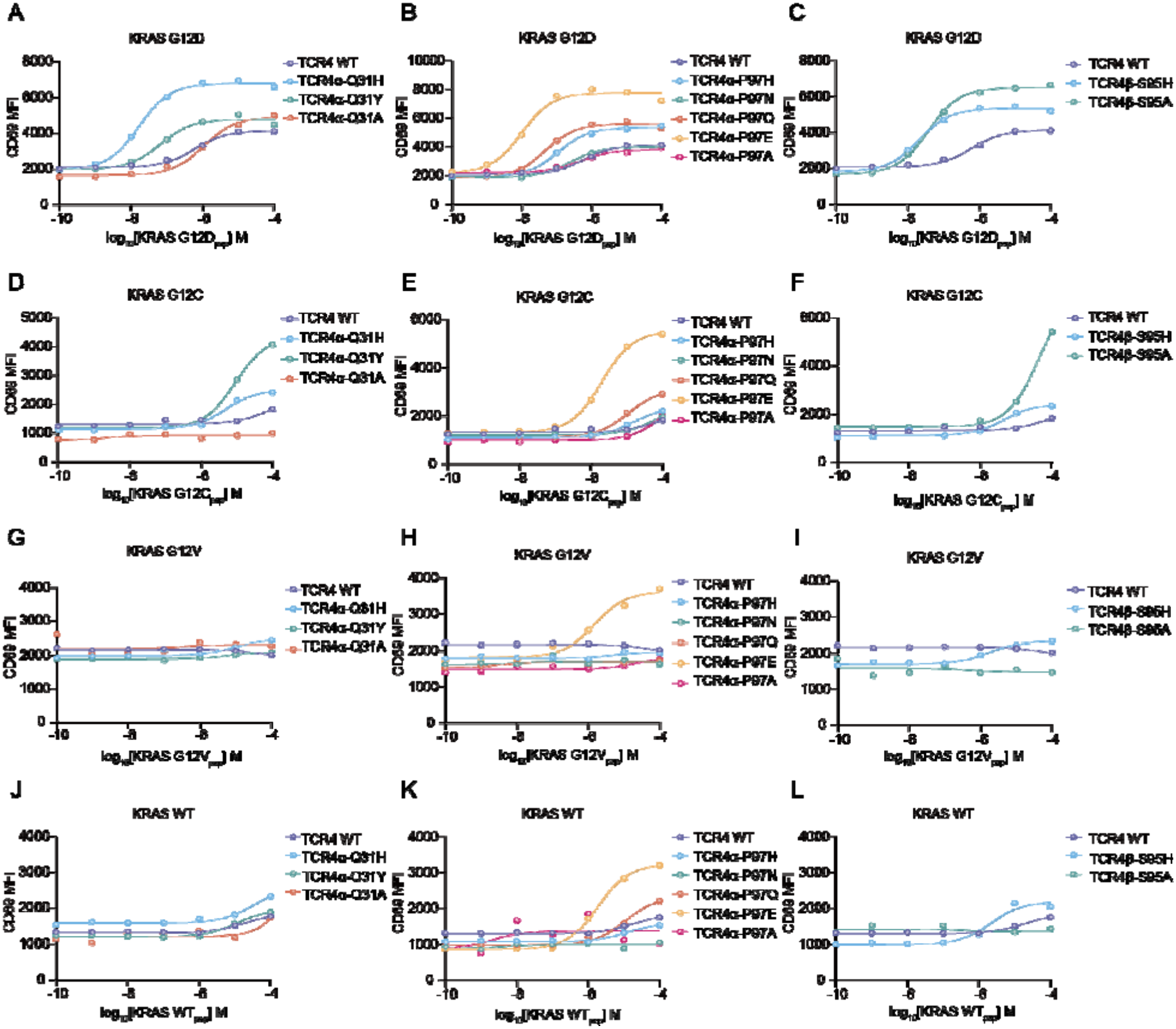
Saturation mutagenesis of three hotspot residues identified by histidine scanning of TCR4. (A–C) CD69 dose-response curves of TCR4 WT and selected amino acid substitution variants at TCRα31 (A), TCRα97 (B), and TCRβ95 (C) following KRAS-G12D peptide stimulation. (D–F) CD69 dose-response curves of the indicated TCR4 variants at TCRα31 (D), TCRα97 (E), and TCRβ95 (F) following KRAS-G12C peptide stimulation. (G–I) CD69 dose-response curves of the indicated TCR4 variants at TCRα31 (G), TCRα97 (H), and TCRβ95 (I) following KRAS-G12V peptide stimulation. (J–L) CD69 dose-response curves of the indicated TCR4 variants at TCRα31 (J), TCRα97 (K), and TCRβ95 (L) following KRAS-WT peptide stimulation. Data are presented as mean ± SD of technical triplicates and are representative of three independent experiments.

**Figure S4.**
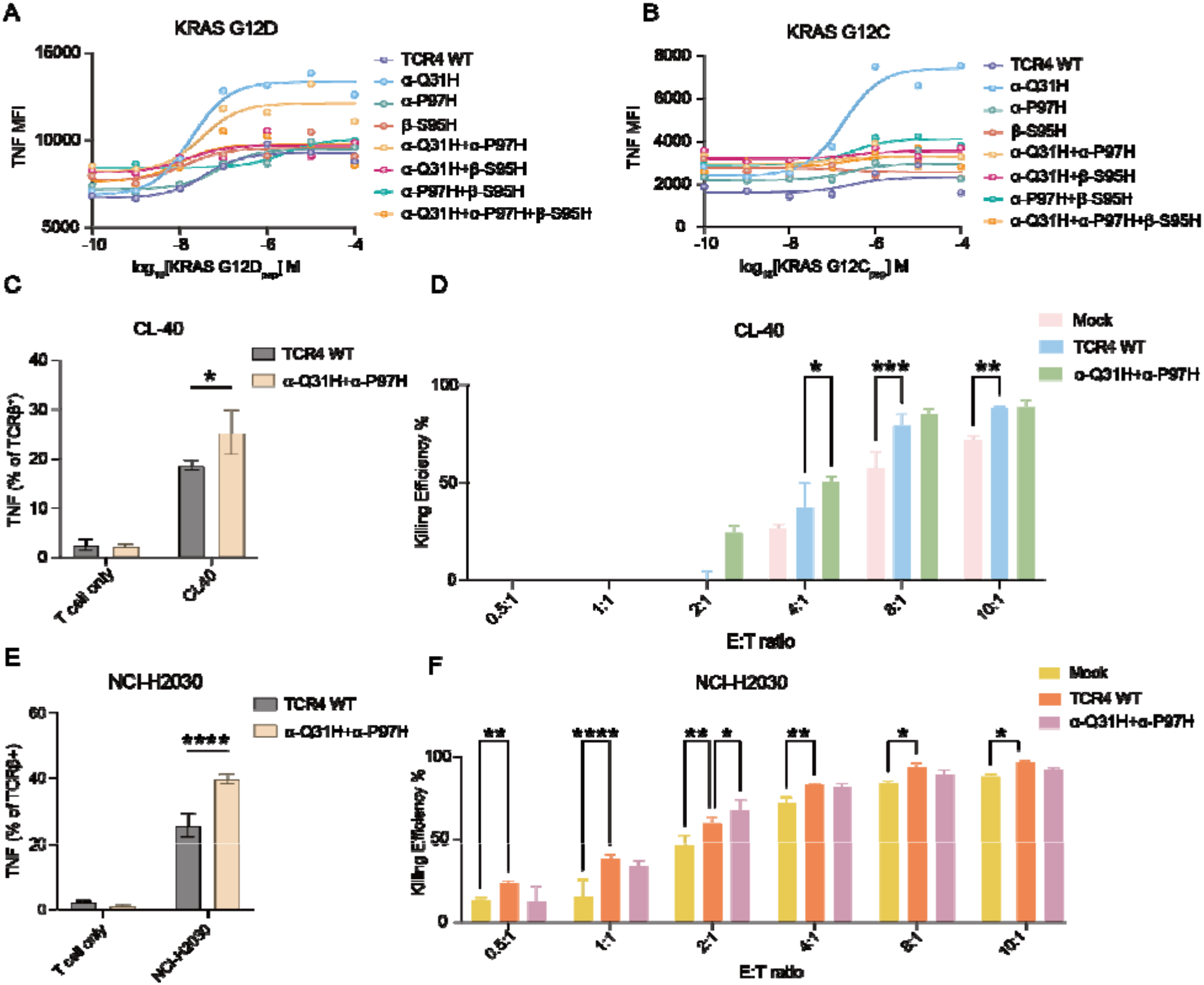
Functional characterization of combinatorially engineered TCR4 variants in vitro. (A, B) TNF dose-response curves of TCR4 WT and single or combinatorial mutants at TCRα31, TCRα97, and TCRβ95 following KRAS-G12D (A) or KRAS-G12C (B) peptide stimulation. (C) TNF responses of primary T cells expressing TCR4 WT or the selected combinatorial variant following co-culture with CL-40 tumor cells. (D) Killing efficiency of the indicated TCR-T cells against CL-40 tumor cells at different E:T ratios. (E) TNF responses of the indicated TCR-T cells following co-culture with NCI-H2030 tumor cells. (F) Killing efficiency of the indicated TCR-T cells against NCI-H2030 tumor cells at different E:T ratios. Data are presented as mean ± SD of technical triplicates and are representative of three independent experiments. Statistical significance was determined by one-way ANOVA (C, E) or two-way ANOVA (D, F). n.s., not significant; \**P* < 0.05; \*\**P* < 0.01; \*\*\**P* < 0.001; \*\*\*\**P* < 0.0001.

**Figure S5.**
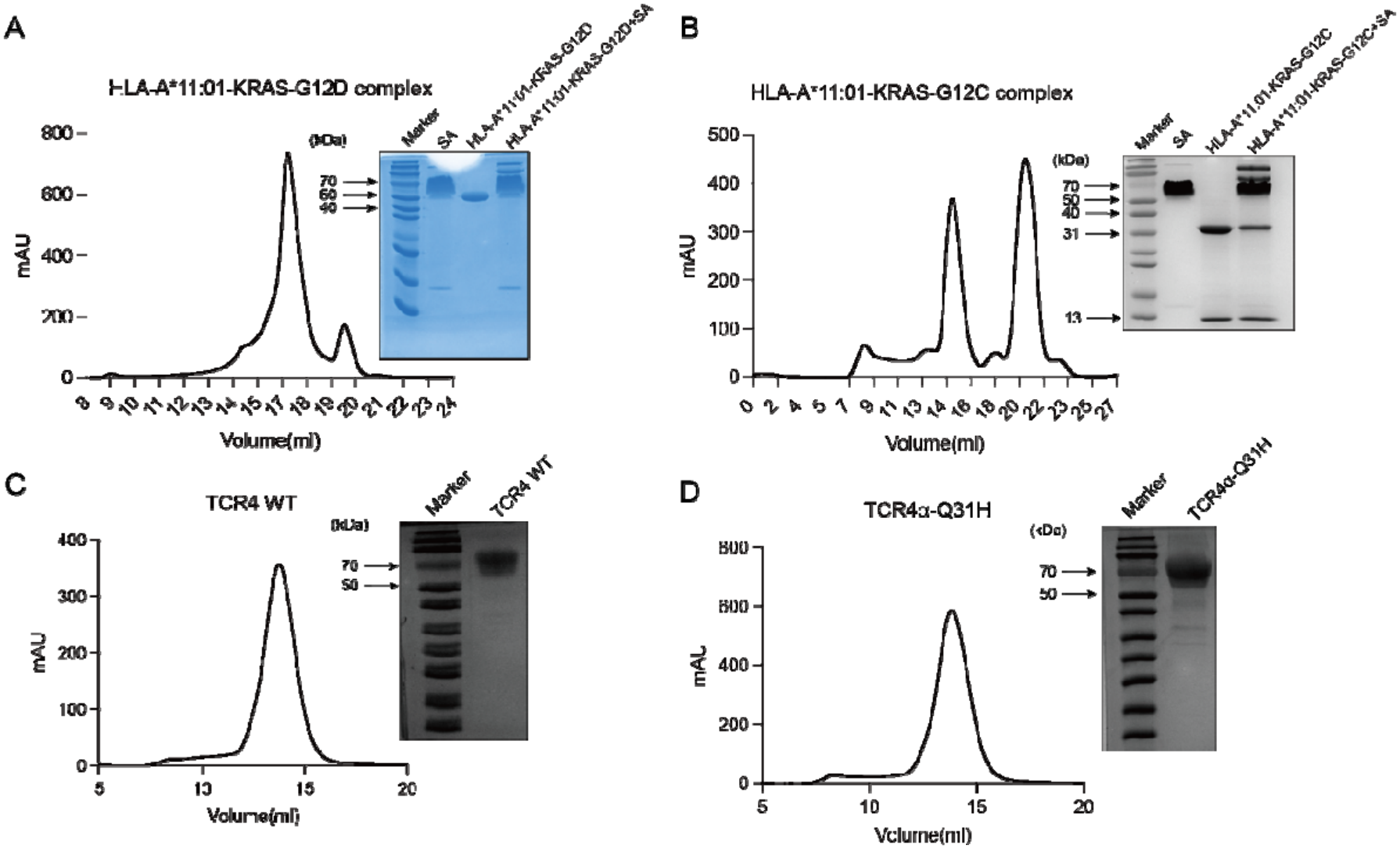
Expression and purification of TCR4 and KRAS peptide–HLA complexes. (A, B) FPLC size-exclusion chromatography (SEC) profiles and corresponding SDS-PAGE analyses of purified HLA-A11:01–KRAS-G12D (A) and HLA-A11:01–KRAS-G12C (B) complexes. (C, D) FPLC-SEC profiles and corresponding SDS-PAGE analyses of purified recombinant TCR4 WT (C) and TCR4α-Q31H (D).

**Figure S6.**
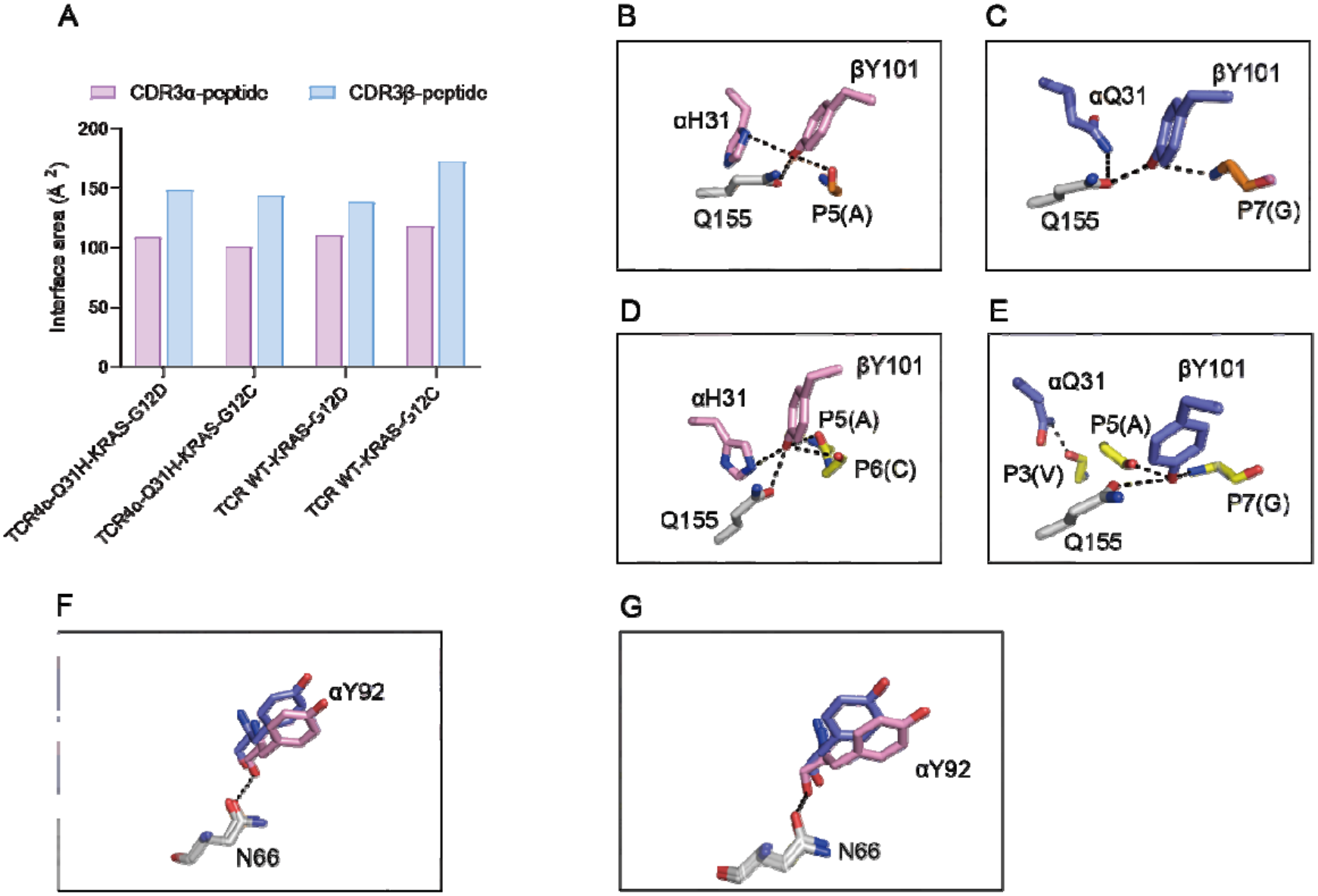
Structural analysis of TCR4 WT and TCR4α-Q31H bound to KRAS G12D and G12C peptides with HLA-A11. (A) Buried surface area (BSA) at the peptide-CDR3α interface and peptide–CDR3β interface across the four AlphaFold3 (AF3)-predicted complexes (KRAS G12D and G12C peptides bound to TCR4 WT or TCR4α-Q31H TCRs). (B–E) Detailed local interaction networks at α-chain position 31. (B) TCR4α-Q31H–KRAS-G12D and (C) TCR4 WT–KRAS-G12D complexes. (D) TCR4α-Q31H–KRAS-G12C and (E) TCR4 WT–KRAS-G12C complexes. TCR4 WT is shown in pink, TCR4α-Q31H in blue, KRAS-G12D peptide in orange, KRAS-G12C peptide in yellow, and HLA-A11 in gray. Key residues are displayed as sticks, with hydrogen bonds indicated by black dashed lines. (F–G) Structural superposition of WT and αQ31H TCR4 complexes highlighting the mutant-specific hydrogen-bond interaction between the CDR3α loop and the MHC α1 domain. (F) Superposition of TCR4 αQ31H–KRAS G12D and TCR4 WT–KRAS G12D. (G) Superposition of TCR4 αQ31H–KRAS G12C and TCR4 WT–KRAS G12C. Key residues αY92 and N66 are shown as sticks, and the hydrogen bond is indicated by a black dashed line. The color scheme is the same as in (B–E).

